# Medial entorhinal–hippocampal pTau accumulation preferentially disrupts the temporoammonic pathway, reported by altered theta-gamma oscillations and impaired path integration

**DOI:** 10.64898/2026.12.01.770518

**Authors:** C. J. Clarke-Williams, P. Kerekes, M. Krstulovic, H. Ho, G. Ppasia, P. Maglio-Cauhy, K. E. Duff, M. Bauza, J. Krupic

**Author notes:** Correspondence (C.C.W.), (J.K.).

## Abstract

Hyperphosphorylated tau (pTau) accumulates in the entorhinal–hippocampal formation before neurofibrillary tangles form, one of the earliest pathological events in Alzheimer’s disease and frontotemporal dementia. Path integration deficits, reflecting dysfunction of the medial entorhinal cortex (mEC) and hippocampus, are among the earliest cognitive impairments. Whether and how early pTau disrupts circuit function to cause these deficits is unknown. Using Neuropixels 2.0 recordings from mEC and Hpc in navigating humanized-tau mice, we show that the direct mEC→CA1 (temporoammonic) pathway is preferentially impaired relative to the trisynaptic pathway. This manifested as faster theta cycles during mid-gamma activity, weakened theta–mid-gamma coupling and non-linear divergence in network flexibility; which scaled with spatial navigation impairment. Single-unit changes, most prominent in putative CA1 interneurons, converged on the same pathway. Consistently, as a population, CA1-projecting mEC neurons accumulated more pTau than DG/CA3-projecting neurons. Thus, pre-tangle pTau disrupts entorhinal–hippocampal function in a pathway-specific manner, providing an early circuit and behavioural signature of tauopathy.

**In brief:** Clarke-Williams et al. find that, before tangles form, phospho-tau preferentially impairs the temporoammonic pathway from entorhinal cortex to CA1. Disrupted theta–mid-gamma coupling and CA1 interneuron firing track path integration deficits, and the neurons carrying the most tau are not those driving circuit failure.

**Highlights:**

- Early pTau preferentially impairs the direct mEC→CA1 (temporoammonic) pathway
- Faster, hyper-inflexible theta tracks navigation deficits under path integration
- Mid-gamma-coupled CA1 interneurons predict theta frequency in tauopathy mice
- Reelin-expressing cells carry most pTau, but CA1-projecting neurons dominate circuit failure

## Introduction

Accumulation of pre-tangle hyperphosphorylated tau (pTau) in the entorhinal cortex is one of the earliest stages of Alzheimer’s disease (AD), preceding the appearance of amyloid-beta plaques in this region.^1–3^ It has been linked to interference with synaptic, circuit-level,^4–7^ and large-scale entorhinal-hippocampal network dysfunction,^8,9^ with pTau burden showing a strong correlation with cognitive decline in humans and animal models.^10–12^ In particular, path integration (navigation by integrating self-motion signals), which critically depends on the medial entorhinal cortex,^13,14^ was reported to be selectively impaired in individuals at a higher risk of AD, preceding clinically diagnosed general memory impairments,^15–20^ and before detectable structural brain changes.^21^ The neural signatures linked to these early-stage navigational failures remain poorly understood. Animal models of AD-related pathology consistently show circuit and cellular alterations in the medial entorhinal cortex (mEC) and hippocampus (Hpc), including altered mean firing rates,^22–24^ reduced burst firing,^25,26^ degraded spatial representations,^22–24,27^ and reduced hippocampal theta and gamma power.^23,25,27,28^ However, these studies examined more advanced stages of pathology, when neurofibrillary tangles and neuronal loss are already widespread. The network and behavioural deficits they reported therefore cannot be attributed specifically to pTau accumulation, and they may not reflect the earliest phenotypes.^22,24,25,27–29^ Moreover, behavioural deficits have been linked to mEC–Hpc circuit changes only indirectly and often included widespread amyloid beta accumulation^22,30–32^ (but see ^24^). Thus, it remains unclear whether pTau accumulation alone, before neurodegeneration and in the absence of amyloid-beta accumulation, disrupts mEC–Hpc circuits, which specific network properties and pathways are affected, and how these alterations give rise to spatial navigation deficits.

Here, using high-throughput electrophysiological recordings in the mEC and Hpc in a mouse model with accumulated pTau in the entorhinal-hippocampal formation, navigating in a virtual reality environment, we show that early-stage tauopathy preferentially disrupts the direct monosynaptic (temporoammonic) mEC-Hpc pathway, as revealed by distinct, severity-related changes in theta and mid-gamma oscillations.

## Results

### Early pTau pathology impairs spatial navigation, most severely under path integration

To model early-stage tau pathology, we used the humanized-tau MAPT^S305N;Int10+3^ knock-in mouse (S305N KI),^33,34^ which recapitulates the regional vulnerability of the entorhinal and/or hippocampal areas seen in AD^2,7^ and some frontotemporal dementias (FTDs)^35^ including S305N.^36^ In this model, human tau protein encoded by the S305N mutation is expressed at endogenous levels, with the correct spatio-temporal distribution for human tau. The mutation causes enhanced splicing of 4R tau, which has been shown to accumulate preferentially in pre-tangles of human AD (reviewed in Moloney et al. 2021).^37^ This leads to the accumulation of hyperphosphorylated tau, especially in the somatodendritic compartment of neurons (pre-tangles) within the entorhinal cortex and hippocampus, without tau aggregates or mature neurofibrillary tangle formation. Of note, synaptic loss is extensive but without overt neuronal loss, or glial reactivity.^33,34^ The model therefore isolates the effects of early pTau accumulation from those of later mature tangle formation and neurodegeneration. Isogenic humanized MAPT wildtype knock-in mice^33,34,38^ served as controls.

We first asked whether S305N KI mice showed navigation deficits, and whether these deficits were more severe when navigation relied on path integration, as reported in humans at increased risk of AD.^21,29,39^ Head-fixed mice navigated a 400 cm virtual reality (VR) linear track for a soya milk reward delivered at a fixed location (250 cm). Mice completed two session types (**Figure 1A** and **STAR Methods**). In “cue-based” navigation sessions, the track contained multiple visual cues, allowing mice to use cues to locate the reward. In “path integration” sessions, a segment of the track (150–350 cm from the start) was completely dark, so mice had to locate the reward by path integration. “Path integration” sessions began only after mice reached a stable performance in the cue-based navigation task. Each VR session was accompanied by free foraging in a real square enclosure (**STAR Methods**).

**Figure 1:**
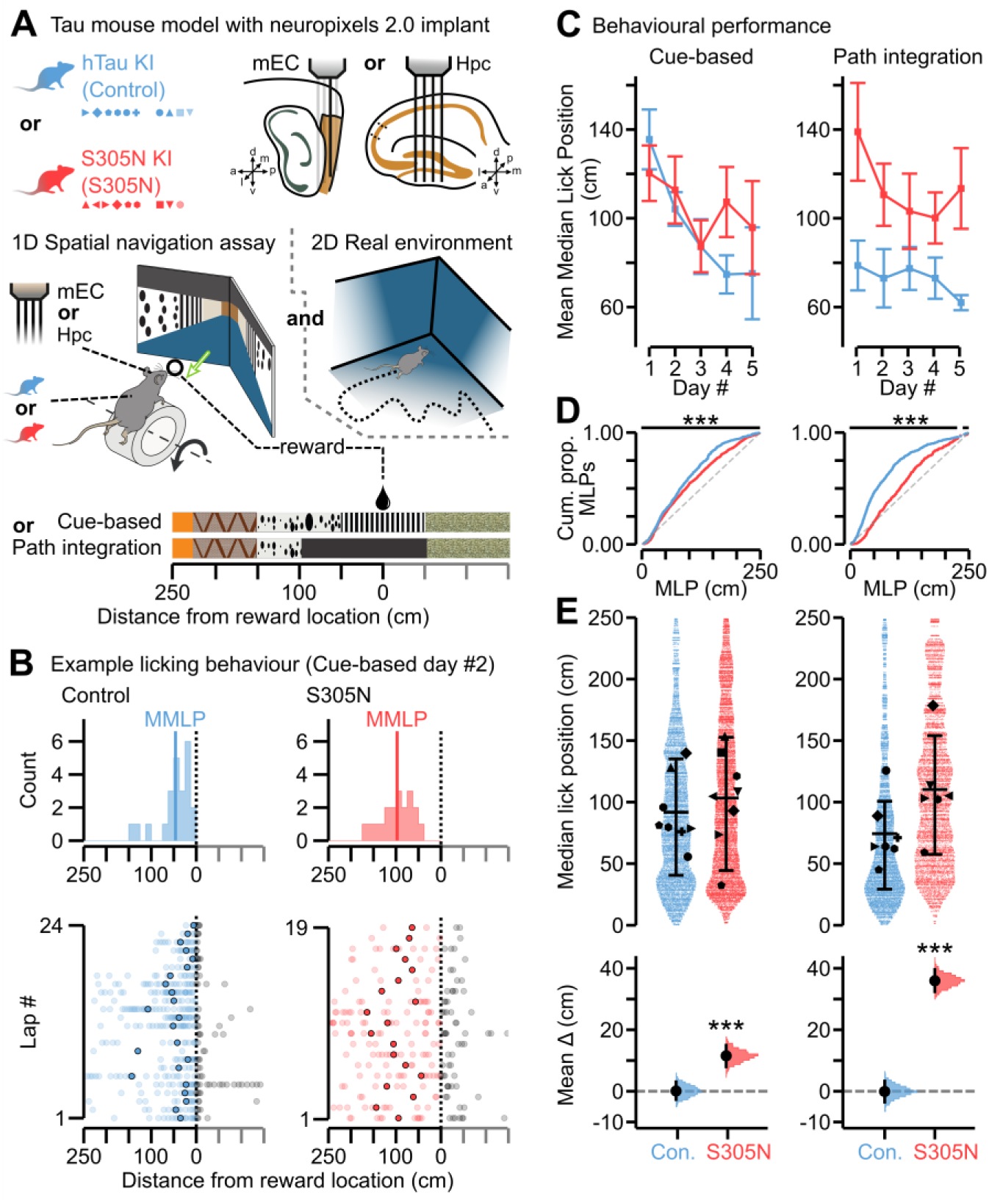
Early pTau pathology impairs spatial navigation, most severely under path integration. **(A)** Top: Neuropixels 2.0 recordings targeted to either medial entorhinal cortex (mEC) or hippocampus (Hpc) were performed from humanized MAPT wild type KI (Control) and S305N KI (S305N) mice. Markers: individual animals throughout figures, faded markers: 2D recordings available only. Bottom: parallel recordings during head-fixed 1D virtual reality navigation assay, using “Cue-based” and “Path integration” session types; and for free 2D environment exploration (**STAR Methods**). **(B)** Bottom: example licking behaviour relative to reward location. Bold dots: median lick positions (MLP). Top: Distribution of lap-wise MLPs for the example sessions. Colored vertical line: mean of MLPs (MMLP). **(C)** Spatial navigation performance curves (MMLP) of mice across days. Error bar: mean ± SEM). **(D)** Cumulative over-representation plot of MLP distribution along the track. **(E)** MLP difference between genotypes. Top: beeswarm plot of lap-wise MLPs for all sessions. Coloured points: MLPs; black lines: mean and interquartile range; black markers: animal means (MMLP). Bottom: mean difference estimation of MLPs between genotypes. *n* (“cue-based”, “path integration”) = 8,7 control and 8,6 S305N animals. Thick coloured lines in **(D)**: significant (p < 0.05) over- or under-representation (above or below diagonal grey dotted line). *** in (E): p < 0.001; bootstrapped resampled permutation test.

In the VR tracks, mice demonstrated stereotypical anticipatory behaviours as they approached the reward location, exhibiting increased licking and deceleration at positions preceding the reward, commonly used measures to assess animal’s ability to self-locate and spatial memory (**Figure 1B and S1A**).^40–42^ As mice learned to associate visual cues with the reward location across sessions, licking became more specific to the reward location (**Figure 1C**, “cue-based”). The distance between the anticipatory licks and the true reward location therefore provided a readout of spatial learning and navigation ability. For each lap, we computed the median position of licks preceding the reward (median lick position, MLP) and averaged across laps to obtain a daily performance measure (mean MLP, MMLP; **Figure 1B**). S305N KI mice licked further from the upcoming reward than controls, and this deficit was more pronounced in “path integration” sessions (**Figure 1C-E**). On average, S305N KI mice also ran more slowly in VR, but with slightly opposing or no differences observed in the real environment; **Figure S1A-B**). This indicated that the reduced speed was specific to the navigation task rather than a motor impairment. We thus concluded that early pTau pathology in the entorhinal–hippocampal system was sufficient to impair spatial navigation, with the largest deficits related to path integration demands, mirroring findings in humans at risk of AD.

### Early pTau pathology increases theta frequency and weakens mid-gamma coupling, linking monosynaptic mEC-CA1 pathway dysfunction to navigation deficits in an early tauopathy mouse model

In humans, pTau burden is associated with large-scale entorhinal–hippocampal network dysfunction and cognitive decline.^8,9^ We therefore asked whether the navigation deficits of S305N KI mice are linked to altered mEC–Hpc network activity. In this network, theta (∼ 4–11 Hz) oscillations are thought to organize computations within each cycle according to ongoing memory demands. Spatially tuned CA1 activity nested within theta cycles reports distinct inputs from upstream CA3 and entorhinal regions.^43–58^ We therefore hypothesized that pTau-associated pathology, such as synaptic loss, which might significantly impact network connectivity, would be reflected in disrupted theta activity in S305N KI mice.

To proceed, for each animal, we selected a single local field potential (LFP) channel located in the putative mEC layer 3 (L3) or the CA1 pyramidal layer. Channels were identified using layer-specific electrophysiological signatures^50,59–66^ and cross-referenced with histology (**Figure 2A-B** and **STAR Methods**). To capture the non-sinusoidal waveform of theta and to control for locomotion speed on a cycle-by-cycle basis, we decomposed LFPs using masked empirical mode decomposition (**Figure S2A-B** and **STAR Methods**).^67–69^ We found that theta cycle frequency was faster in S305N KI mice in both mEC L3 and CA1, with this increase persisting after controlling for speed (**Figure 2C-F**).

**Figure 2:**
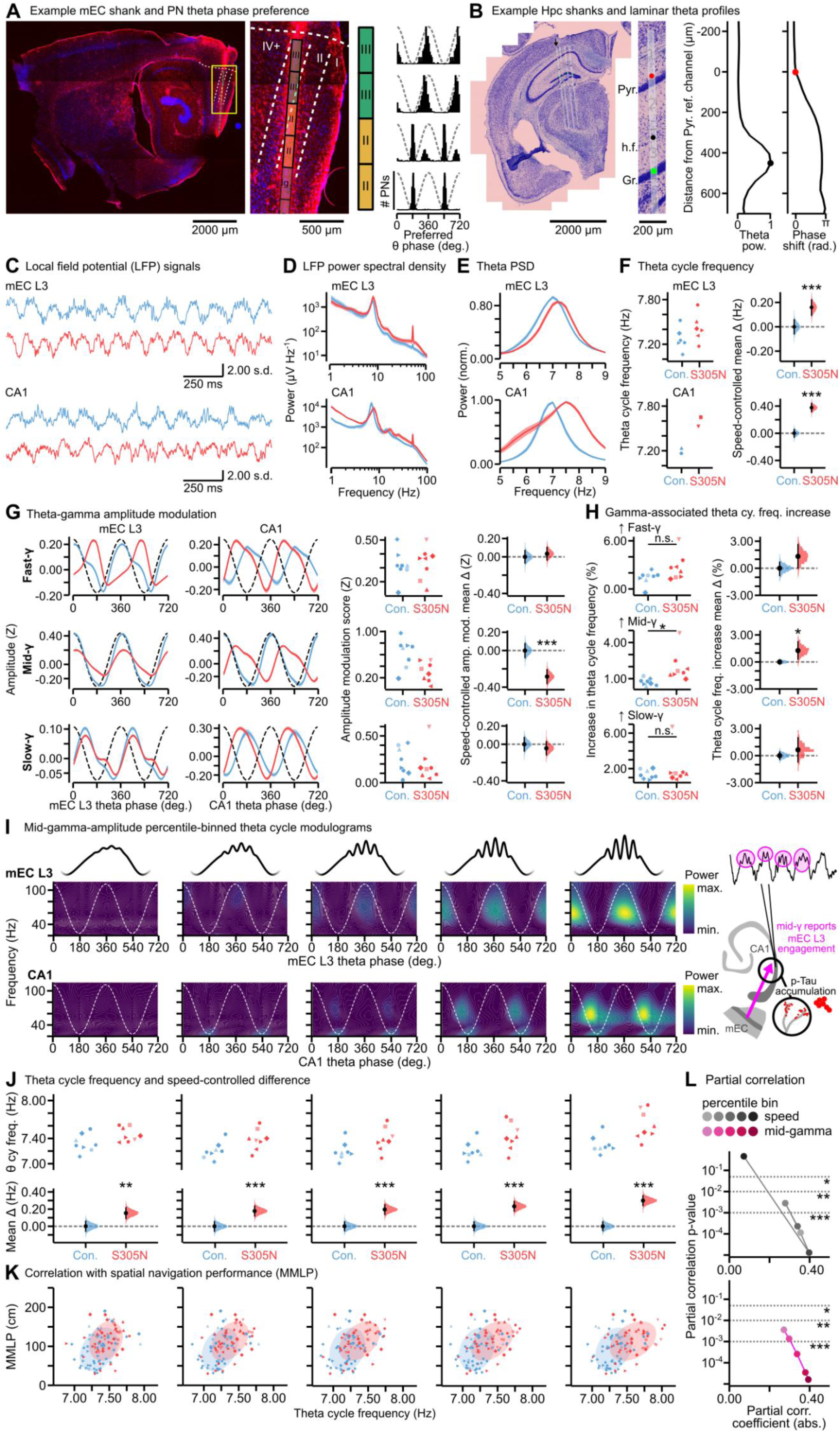
Increased theta cycle frequency in the mEC–Hpc network of S305N KI mice related to pathological mid-gamma-reported circuit operations and spatial navigation deficits (A) Example mEC Neuropixels 2.0 shank implant GFAP (red) + DAPI (blue) histology with overlaid shank layer assignment guided by theta phase preferences of principal cells (right-most histograms). See also: **STAR Methods**. **(B)** Example Hpc Neuropixels 2.0 shanks implant Nissl staining (purple) histology with overlaid reference channel assignments (CA1 Pyramidal layer (Pyr.), hippocampal fissure (h.f.), and Dentate Gyrus Granular layer (Gr.)), guided by theta-based (power and phase) electrophysiological features (right-most plots and **STAR Methods**). **(C)** Example local field potential (LFP) traces from a Control and S305N KI mice for mEC (L3) and Hpc (CA1 Pyr.) reference channels. **(D-E)** Power spectral density (PSD) of LFP (**D**) and theta signals (**E**) between genotypes for each recording reference site (rows). Coloured lines and fill: bootstrapped resampled mean ± SEM over recording day sessions. **(F)** Right: Mean theta cycle frequency for each mouse. Left: speed-controlled theta cycle frequency difference estimation. **(G)** Theta phase-amplitude coupling for fast-, mid- and slow-gamma activities (rows). Left: PAC curves between genotypes for mEC L3 and CA1 (columns). Middle: beeswarm plot of mean gamma modulation scores for each animal. Right: cycle-**s**peed-controlled difference estimation plots for gamma modulation scores. **(H)** Percentage increase in theta cycle frequency for high-gamma-amplitude (top-20%) theta cycles. Right: beeswarm plot of animal means (bolder color: mEC; faded color: Hpc); Left: difference estimation using animal datapoints. **(I)** Theta-phase-frequency modulogram plots, split by theta cycles according to mid-gamma amplitude percentile bin for examplemEC (top) and Hpc (bottom) mice. Right schematic: depicts prior-reported evidence^46,47,51,58,70^ that dCA1 theta-nested mid-gamma activity reports mEC L3 input; and speculation informed by **(G-H)** that this pathway is especially vulnerable in early-stage tauopathy. **(J)** Theta cycle frequency differences for increasing mid-gamma amplitude percentile bins (columns). Top: beeswarm plot of animal theta cycle frequency means. Bottom: speed-controlled mean difference estimation. **(K)** Scatter plots of spatial navigation performance (MMLP) as a function of the animal-session-wise theta cycle frequency mean, corresponding to each mid-gamma amplitude percentile bin (columns). Colored ovals and fill: 1 SD covariance ellipses corresponding to each set of genotype-associated data points. **(L)** Partial correlation coefficients (absolute values; x-axis) and p-values (y-axis) for MMLP and speed-percentile-binned, controlling for mid-gamma amp. (top) or mid-gamma-amp.-percentile-binned, controlling for speed (bottom) theta cycle frequency. Coloured dots: percentile-bin identity. *n* = 8 Control (6 mEC; 2 Hpc) and 8 S305N KI (6 mEC; 2 Hpc) mice, each with up to 5 “Cue-based” and 5 “Path integration” session datapoints (see **STAR Methods**). **,*** in (**F**, **G**, **J**): Speed-controlled bootstrapped resampled permutation test. * in **(H)**: permutation test. *,**,*** in **(L)**: p < 0.05, 0.01, 0.001; partial correlation p-value (y-axis).

We next asked whether this pathologically-implicated theta signature preferentially reflects specific input pathways, which can be distinguished by gamma sub-bands. Theta-nested mid-gamma activity reports direct mEC layer 3 (L3) input to CA1 (monosynaptic pathway),^46,51,56–58,70^ whereas slow-gamma reports CA3 input to CA1,^46,51,53,56,57^ which is a final node of the indirect trisynaptic mEC layer 2 (L2)-CA1 pathway. We therefore compared theta-gamma coordination across fast (∼77–150 Hz), mid (∼41– 76 Hz), and slow (∼20–40 Hz) gamma (**Figure S2C**). Genotype effects on theta–gamma phase– amplitude coupling (PAC) were largest for mid-gamma. S305N KI mice showed reduced mid-gamma PAC after controlling for locomotion speed and recording site (**Figure 2G**). Consistent with this, the increase in theta frequency during high-amplitude (>80th percentile) gamma was significant only for mid-gamma (**Figure 2H**).

If mid-gamma indexes mEC–CA1 interactivity and pTau pathology is most focused on this pathway, pathological effects should be strongest when this interaction is most engaged. Indeed, the genotype effect on speed-controlled theta frequency increased with mid-gamma amplitude (**Figure 2I-J**). Concurrently, across these mid-gamma amplitude percentile bins, theta cycle frequency also correlated more strongly with poorer spatial navigation performance in general (**Figure 2K**). This correlation pattern persisted after partial correlation analysis to account for speed, whereas binning by speed while controlling for mid-gamma amplitude produced no such incremental correlation trend (**Figure 2L**). Together, these results link theta frequency increase in S305N KI mice to direct, mid-gamma-reported mEC-CA1 interaction and to navigation deficits, and suggest selective vulnerability of the monosynaptic mEC-CA1 pathway.

### Mid-gamma-coupled hippocampal interneurons link direct mEC input to theta frequency increase in an early tauopathy mouse model

We next asked whether the oscillatory signatures in S305N KI mice reflect pathology biased toward specific nodes of the mEC–Hpc network. Single units recorded in the mEC and Hpc were classified as putative principal neurons (PNs) or interneurons (INs) using waveform features (**Figure 3A** and **STAR Methods**).^50,71,72^ Each unit was then assigned to a node of a simplified mEC→Hpc circuit model^73–79^ based on its recording site. Namely, mEC layer 2 and 3 PNs and INs represented four distinct nodes, whereas the other four nodes were associated with mEC projection targets in Hpc. The projection targets included PNs and INs in CA3/DG targeted by mEC layer 2 ‘ocean cells’ (mEC L2o), and PNs and INs in CA1 targeted by mEC layer 3 and layer 2 ‘island cells’ (mEC L3/2i) (**Figure 3B**, **S3A-E** and **STAR Methods**).^73,74,76,77,79^ This assignment yielded eight circuit nodes (**Figure 3C**). For each node, we estimated bootstrapped resampled S305N KI-versus-Control effect sizes (Cohen’s d)^80^ for mean firing rate, burstiness, and theta- and gamma-spike coupling. Using Factor Analysis, we projected cells onto a resulting perturbation factor space (**Figure S3F**; **STAR Methods**) to explore the differences in firing perturbations between the circuit node cell groups and to assess the importance of these firing metrics. We found that burstiness and mid-gamma spike coupling loaded most strongly onto the factors (**Figure S3F**). S305N KI mice showed reduced burstiness in mEC L3 INs and in CA1 interneurons (**Figure 3D** and **S3F**). Hippocampal units showed a general increase in theta and gamma spike coupling in S305N KI mice, with the largest effects for mid-gamma. Entorhinal units instead showed weaker theta coupling, most prominently in L2 units, which are typically more strongly theta-modulated than L3 units (**Figure 3D**).^50,76,79,81,82^

**Figure 3:**
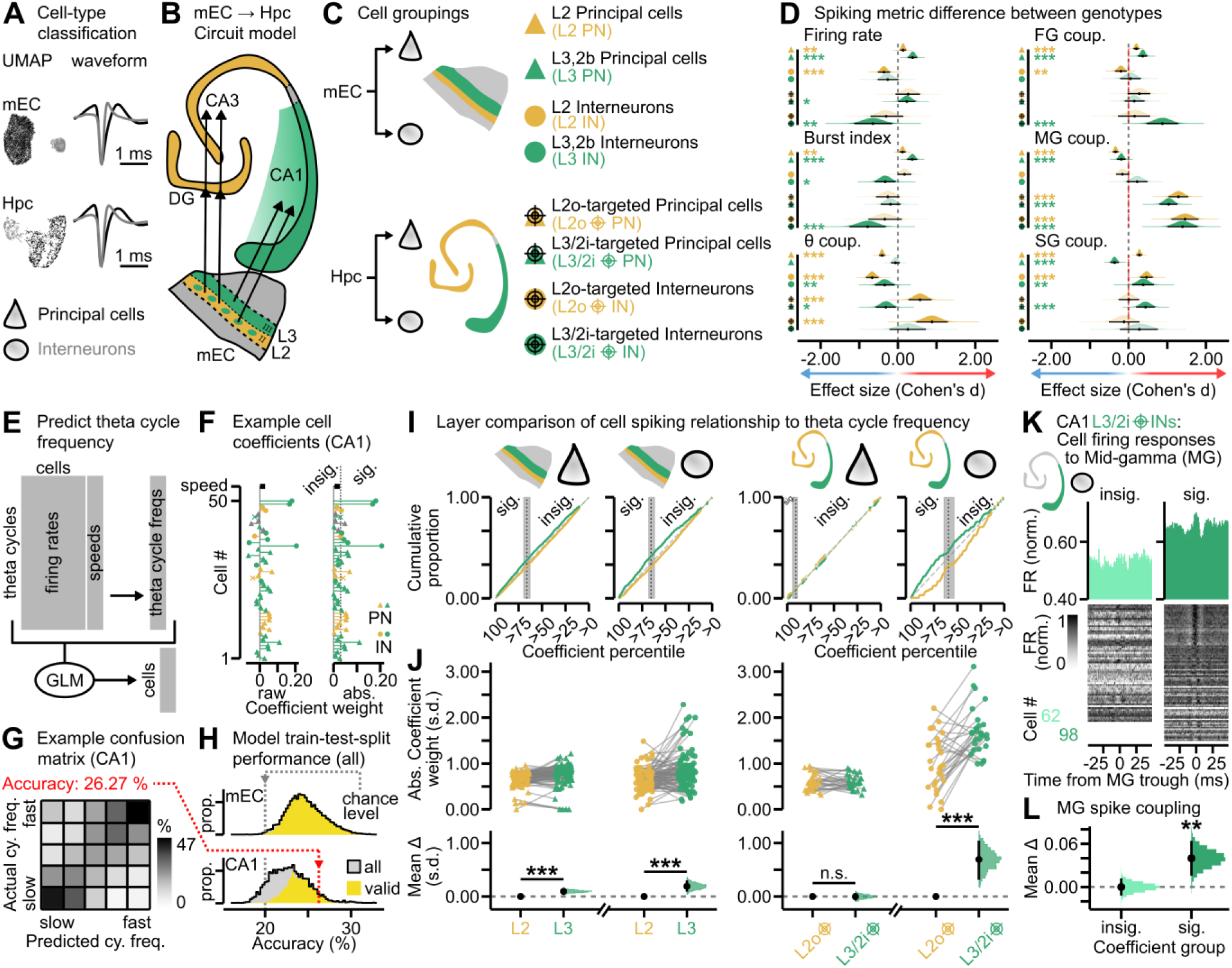
Tauopathy-related firing pattern changes in mEC–Hpc L3/2i interneuron pathway-related cell types with biased correlations to theta cycle frequency associated with stronger mid-gamma modulation (A) Spike-waveform-based cell classification showing UMAP embedding (left) and average spike waveforms (right) for cells recorded from mEC- (top) and Hpc- (bottom) implanted animals. **(B-C)** Framework for compartmentalisation and comparison of key nodes in mEC–Hpc circuitry at the cellular level, using a simplified mEC→Hpc layer 2/3 circuit model **(B)** to instruct corresponding cell groupings **(C)**. **(D)** Bootstrapped resampled effect sizes (Cohen’s d)^80^ for genotype differences across cell groupings (y-axis) and firing metrics (subplots). **(E)** Assessment of cell firing relationships to theta cycle frequency using Generalised Linear Models. **(F)** Example Raw (left) and absolute-valued (right) cell-vector coefficients. Dark-grey dotted line: threshold to distinguish cells with coefficient contributing above chance-level prediction accuracy (“sig.” versus “insig”; see **STAR Methods**). **(G)** Example confusion matrix (mean over train-test-splits) for model in **(F)**. Accuracy was assessed using equally-populated theta-cycle-frequency percentile bins. **(H)** Distribution of test-train-split accuracies from all animal session models; with accuracy distributions of valid models (robustly accurate) in yellow; which were selected for the analysis from hereon. **(I-J)** Comparison of cell subcircuit-specific firing relationships to theta cycle frequency using GLM coefficients, split by mEC→Hpc circuit model node groupings (columns). Rank-over-representation plot comparing session-normalised model coefficient distribution for L2o-versus-L3/2i-related cells is shown in **(I)**. Dark-grey dotted line and fill: mean ± SD of model coefficient thresholds for above-chance-contributing significance. **(J)** shows paired analysis between layer grouping contingents. Top: beeswarm plot showing mean session-normalised coefficient values (y-axis) for each model (data points). Bottom: Paired mean difference estimation plot corresponding to the above data points. **(K-L)** Assessment of mid-gamma-associated spike modulation of L3/2i-targeted hippocampal interneurons. Mean max.-normalised firing responses of insignificantly (left) and significantly contributing (right) cells triggered by mid-gamma troughs are shown in **(K)**. Raster: trough-averaged cell-wise firing responses. **(L)** shows bootstrapped resampled difference estimation to compare mid-gamma spike modulation between insig. and sig. cells **(L)**. See also: **Figure S3I**. Sample sizes are given as (Control, S305N KI). Number of cells: mEC L2o PNs (7081, 9473), L3/2i PNs (3886, 4220), L2o INs (1323, 1287), L3/2i INs (679, 275); Hpc L2o-targeted PNs (179, 325), L3/2i-targeted PNs (333, 432), L2o-targeted INs (79, 123), L3/2i-targeted INs (78, 162). Number of animals: mEC (6, 6), Hpc (3, 3). Recording sessions: mEC (64, 72), Hpc (28, 25). *, **, *** in **(D, L)**: p < 0.05, 0.01, and 0.001, respectively (bootstrapped resampled permutation test with Benjamini–Hochberg correction **(D)**). Thick coloured lines in **(I)** denote significant (p < 0.05) over- or under-representation (above- or below-diagonal gray dotted line) of session-normalised cell coefficients compared to a randomly permuted null distribution. *** in (J): p < 0.001: paired permutation test, with Bonferroni correction.

We next asked whether these node-specific changes relate to the theta frequency increase in S305N KI mice. We fitted speed-accounted generalized linear models (GLMs) that predicted the frequency of individual theta cycles based on cell-wise firing-rate vectors sampled over theta cycles (**Figure 3E**). Each unit’s coefficient magnitude indicated its relative contribution to predicting theta frequency. Model accuracy was assessed by a repeated train-test-split procedure. A coefficient threshold was defined for each model to separate units that contributed to above-chance prediction (‘sig.’) from those that did not (‘insig’; **Figure 3F-H** and **STAR Methods)**. Consistent with previous work,^47,83,84^ we found that L3/2i-targeted Hpc INs showed both the largest firing deficits (**Figure 3D** and **S3F-G**) and the strongest relationship to theta frequency (**Figure 3I-J** and **S3H**). We therefore reasoned that hippocampal interneurons predictive of theta frequency might preferentially receive mEC L3/2i input and would therefore show significant mid-gamma modulation of their firing.^45,85^ Indeed, theta-frequency-predicting L3/2i-targeted Hpc INs were more strongly modulated by mid-gamma than non-significant ones (**Figure 3K-L)**. In contrast, no such modulation effect for theta, fast-gamma, or slow-gamma was observed (**Figure S3**I). Together with the mid-gamma dependence of theta frequency changes (**Figure 2**), these results suggested that the mEC L3/2i→CA1 pathway is implicated in the emergence of theta-frequency-based signatures of early tauopathy.

### Non-linear changes in cycle-to-cycle theta frequency flexibility track navigation deficits in an early tauopathy mouse model

Memory-guided behaviour served by the mEC—Hpc network depends not only on precisely timed neural activity reported by theta-organised gamma oscillatory activity, but also on the network’s ability to flexibly switch between distinct input streams supporting encoding and retrieval regimes.^43,47,55,88–92^ We reasoned that this switching would be reported by dynamic variation in theta cycle duration,^57,91,93^ and that the behavioural deficits of S305N KI mice might be accompanied by impaired cycle-to-cycle variation. To test this, we constructed theta cycle transition (TCT) matrices, which described the probability of frequency transitions between successive theta cycles (**Figure 4A-C** and **STAR Methods**). From each matrix, we derived an inflexibility score. Negative scores indicated a bias towards changing frequency between successive cycles (“flexible”); and positive values indicated a bias towards repeating a similar frequency (“inflexible”) (**Figure S4A-B**). Controlling for locomotion speed, S305N KI mice showed lower flexible and higher inflexible transition probabilities compared to controls (**Figure 4D**). Notably, the effect was driven by a subset of S305N KI mice (hereafter “hyper-inflexible”), whereas the remaining S305N KI mice (“hypo-inflexible”) showed the opposite bias compared to tightly distributed control levels (**Figure 4E**). We noted clear separation of session-wise TCT matrices in Principal Component space, and reduced TCT dimensionality of hyper-inflexible animals (**Figure 4F** and **S4C-E**). This divergent separation of hypo-and hyper-inflexible S305N KI mice persisted after controlling for locomotion speed – and were consistently upheld across speed ranges where no or small speed differences were observed (**Figure 4G** and **S4F**). Supporting the notion that these divergent inflexibility profiles captured a pathologically relevant dimension of early tauopathy, we observed that both (speed-controlled) theta cycle frequency and spatial navigation performance showed larger effect sizes versus control animals for hyper-inflexible compared to hypo-inflexible S305N KI mice (**Figures 4H-I**). Specifically, only hyper-inflexible S305N KI animals showed spatial navigation deficits during cue-based navigation; and exhibited up-scaled deficits in “path integration” sessions (**Figure S4G**). We concluded that TCT inflexibility captured a non-linear, severity-related dimension of early tau pathology in S305N KI mice.

**Figure 4:**
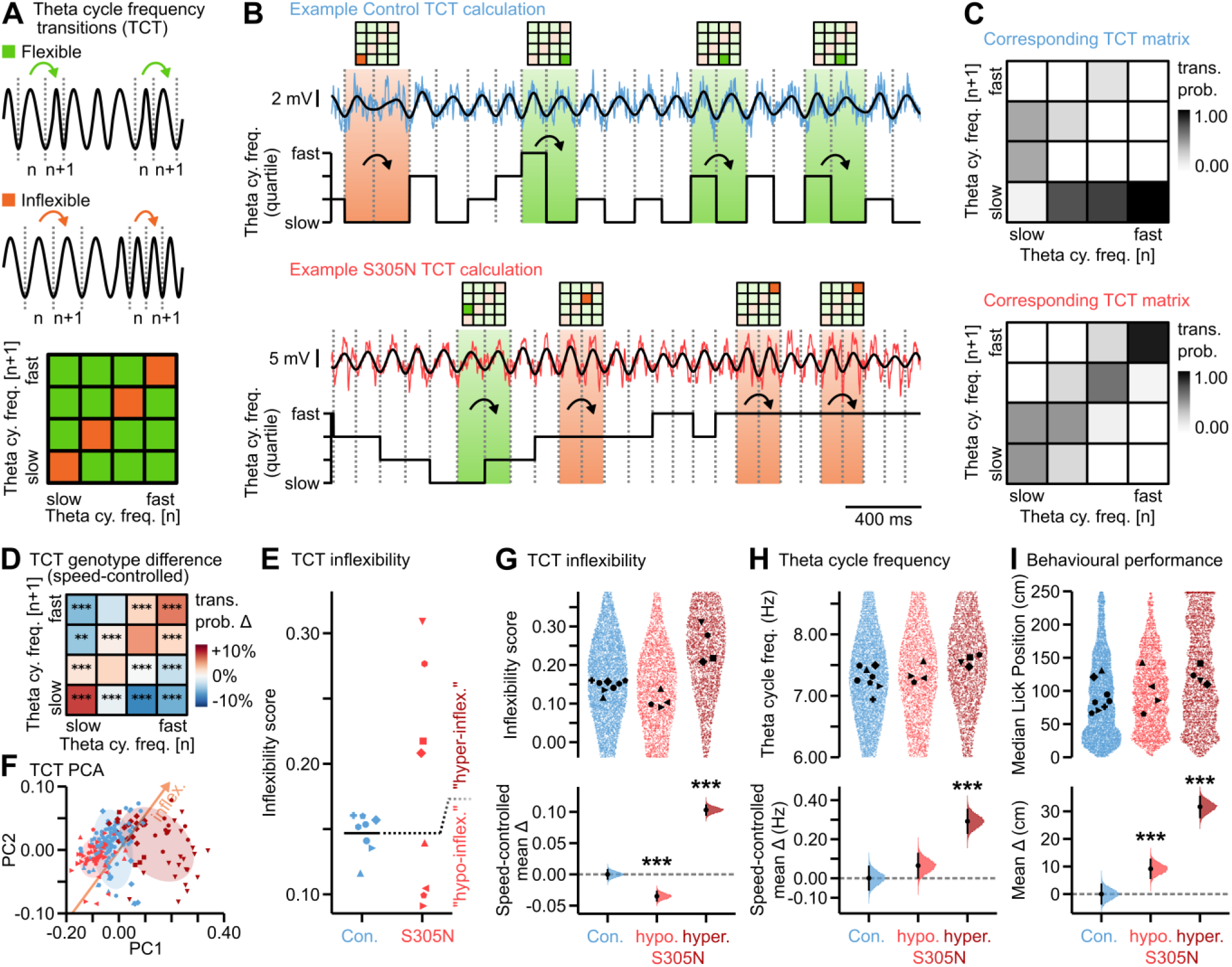
Hyper-inflexible theta cycle transition properties related to severity of spatial navigation deficits (A) Describing theta cycle frequency transition (TCT) statistics. Top: “flexible” or “inflexible” transitions change or repeat frequency in successive theta cycles, respectively. Bottom: these statistics were described via the TCT matrix. **(B)** CA1 LFP (thin coloured line) and theta signal (thick black line) with the theta cycle frequency quartile bin for each corresponding cycle plotted below for example control (top) and S305N KI (bottom) mice. **(C)** Raw TCT matrix corresponding to the example theta signal (see **STAR Methods**). **(D)** Speed-controlled theta cycle frequency transition probability difference between S305N KI and Control mice. **(E)** Beeswarm plot of animal-wise mean TCT inflexibility scores calculated from window-wise mean TCT matrix inflexibility scores (see **Figure S4A-B** and **STAR Methods**). Black horizontal line: mean of Control animals, used to split S305N KI mice into “hypo-inflexible” and “hyper-inflexible” subgroups (red and darker red colors from hereon). **(F)** Principal Component projections of session-averaged TCT matrices (see **Figure S4C-D**) for each session with overlaid inflexibility axis to visualise variation related to inflexible TCT statistics. Coloured ovals and fill: 1 SD covariance ellipses corresponding to each genotype-subgroup-labelled set of data points. **(G-I)** Speed-controlled (for **G-H**) differences in TCT inflexibility **(G)**, theta cycle frequency **(H)** and spatial navigation performance between subgroups. Top: beeswarm plot of windowed bootstrapped data points (colored points) with animal means as larger black dots. Bottom: speed-controlled (for **G-H**) **r**esampled bootstrapped mean difference estimation for each metric. *n* = (8, 4, 4) Control, S305N-hypo-inflexible, S305N-hyper-inflexible mice. *, **, *** in (**D**, **G-H**): p<0.05, 0.01, 0.001; speed-controlled bootstapped resampled permutation test. *** in **(I)**: bootstrapped resampled permutation test.

### Theta hyper-inflexibility is linked to the monosynaptic mEC-CA1 pathway and degraded CA1 spatial coding in an early tauopathy mouse model

Mid-gamma oscillations in CA1 are thought to convey direct mEC input during encoding.^51,55,56^ Given that impairment of the monosynaptic mEC→CA1 pathway was most closely linked to theta and mid-gamma changes, we tested if severity-linked TCT hyper-inflexibility might also reflect this pathway-biased pathology. To test this, we focused on theta-referenced firing modulation in the fastest-quartile theta cycles only, because of their prominent association with the theta frequency increase and poor navigational performance. We related single-unit firing to inflexible fast-frequency theta cycle transitions, i.e., successive cycles that repeated at high frequency (**Figure 5A-C**; **STAR Methods**). Theta-related firing associated with these inflexible fast transitions was more strongly observed in L3 than in L2 mEC units (**Figure 5D-E**). The L3 bias scaled with behavioral severity. It was strongest in hyper-inflexible mice, intermediate in hypo-inflexible mice, and least pronounced in controls (**Figure 5E**).

**Figure 5:**
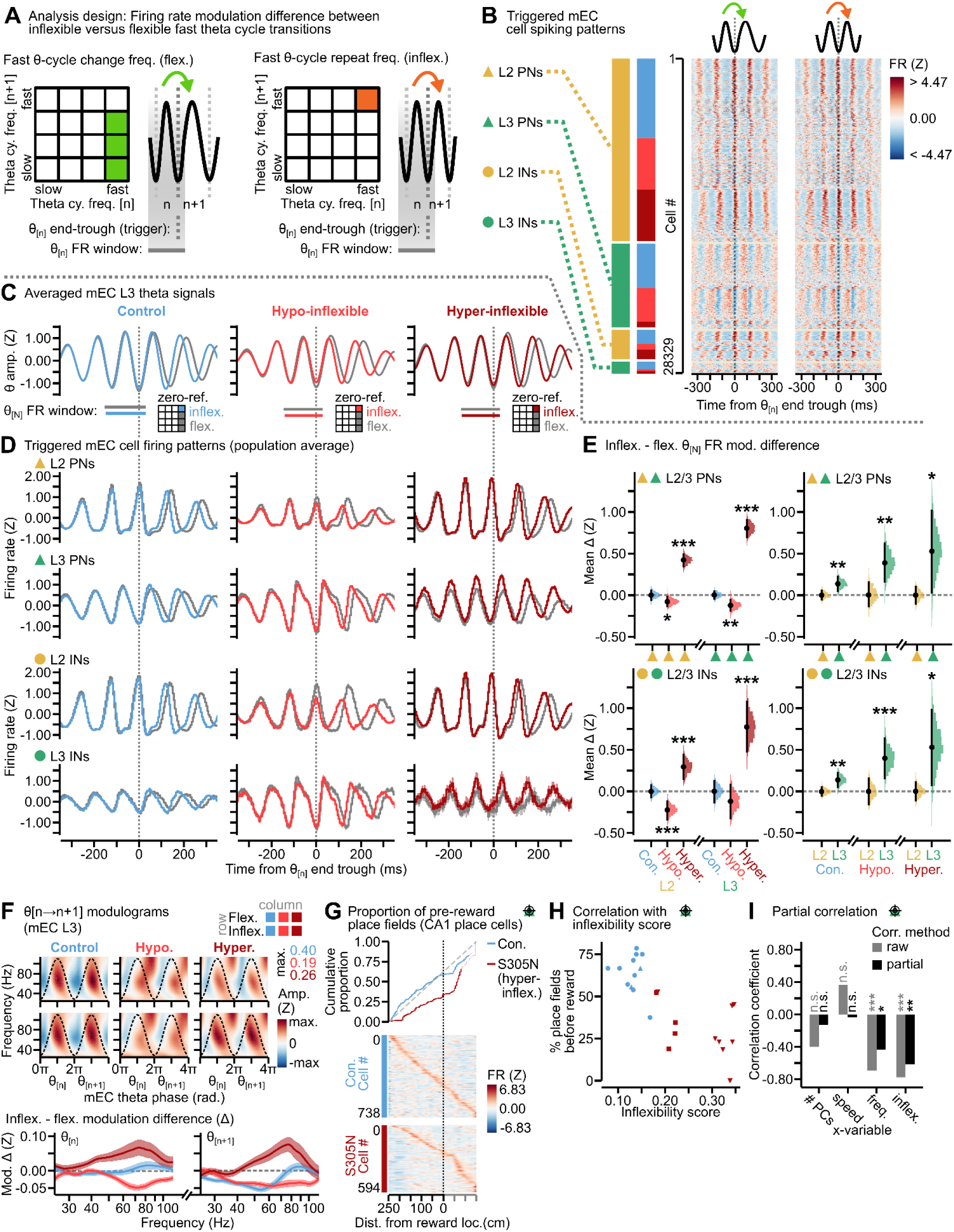
Spiking, mid-gamma and spatial representation correlates of theta cycle transition (TCT) inflexibility related to pathology severity (A-B) Assessment of mEC spiking correlates related to inflexible fast theta cycle frequency transitions (See **STAR Methods**). Raster plots in **(B)** show binned and z-scored firing responses for inflex.-(left) and flex.-(right)-labelled trigger references. Cell ordering is conserved between rasters. Left coloured rectangles: mEC cell grouping identity, as in Figure 3C; right coloured rectangles: genotype subgroup identity of each cell. **(C)** Average z-scored theta signals from flex.-(grey) and inflex.-(color)-labelled theta [n] end-trough triggers for each genotype subgroup (columns). Line and fill: mean ± SEM over animals; horizontal lines: theta-cycle-n firing response window; used for analysis in **(E)**. **(D)** Average firing responses of cells to flex.-(grey) and inflex.-(color)-labelled trigger references, for each mEC cell grouping (rows) split according to genotype subgroup (columns). **(E)** Differences between inflexibility-related increases in theta-cycle-n cell firing rate responses between genotype subgroups (first column) and subgroup-split layer groupings (second column); for mEC PNs (first row) and INs (second row). All subplots show bootstrapped resampled mean difference estimation between the first category of cell-types immediately succeeding the x-axis split (“/ /”). **(F)** Hyper-inflexibility-associated persistence of theta-nested mid-gamma modulation in the mEC. Top: theta [n→n+1] modulograms (see **STAR Methods**). For each modulogram, the animal-bootstrapped mean is plotted. Bottom: inflex.-minus-flex. modulation difference (y-axis) for each supra-theta frequency (x-axis) plotted for theta cycle [n] and [n+1] (columns). Colored lines and fill: bootstrapped mean ± SEM for each genotype subgroup [colour]. **(G)** Top: over-representation plot of CA1 place field (PF)-centre distribution along the 1D spatial navigation assay track. Bottom: raster plot of z-scored firing rates (5 cm bins) for each CA1-PC, split by genotype subgroup (y-axis). **(H-I)** TCT hyper-inflexibility in CA1 is significantly correlated with poorer density of pre-reward spatial tuning profiles of CA1-PCs. **(H)** shows a session-datapoint scatter plot of the proportion of pre-reward place cells (y-axis); as a function of the window-averaged TCT inflexibility score (x-axis). In **(I)**, grey bars show the raw Pearson correlation coefficient values (y-axis) for each variable (x-axis); black bars show the partial correlation coefficient values obtained after regressing out correlation explained by the other covariates. Sample sizes are given as (Control, S305N-hypo, S305N-hyper). Number of cells: mEC L2 PNs (7110, 5223, 4250), L3 PNs (3942, 3836, 384), L2 INs (1335, 511, 776), L3 INs (687, 232, 43); Number of sessions: (98, 50, 27), Number of animals: (6, 2, 2). *,**,*** in **(E)**: p < 0.05, 0.01, 0.001; bootstrapped resampled permutation test, with Bonferoni correction. Thick coloured lines in **(G)**: significant (p < 0.05) over- or under-representation (above or below diagonal grey dotted line). *, **, *** in **(I)**: p < 0.05, 0.01, 0.001; (partial) correlation coefficient p-value, with Bonferroni correction for multiple comparisons.

If hyper-inflexibility reflects persistent engagement of this mid-gamma-associated direct mEC→CA1 pathway, theta–mid-gamma coupling during inflexible theta cycle transitions should similarly mirror this cell-spiking-based signature. Indeed, theta modulation of mid-gamma amplitude was enhanced during inflexible fast transitions in hyper-inflexible mice with diverging profiles mirroring the inflexibility subgroup profiles (**Figure 5F**).

Because hyper-inflexible mice also showed the poorest navigation performance (**Figure 4I** and **S4G**), we next asked whether TCT inflexibility was associated with degraded spatial coding by CA1 place cells (CA1-PC) in the 1D task. Indeed, the density of place fields located before the reward zone was lower in hyper-inflexible S305N KI mice than in controls, with TCT inflexibility strongly correlating with a lower proportion of pre-reward place cells (**Figure 5G-H**). Partial correlation analyses showed that inflexibility score remained the strongest correlate of this measure of spatial representation quality, followed by theta cycle frequency. Running speed and place cell number were not significantly correlated (**Figure 5I**). Together, these results suggested that severity-related increases in inflexible fast theta cycle repetitions reflect L3-biased mEC dysfunction and persistent engagement of mid-gamma-associated input to CA1. This may interfere with reward-oriented CA1 representations and in turn disrupt memory-guided navigation.

### pTau mapping of molecularly defined mEC neurons corroborates bias in monosynaptic mEC→CA1 pathway vulnerability

To test whether the preferential vulnerability of the monosynaptic mEC→CA1 pathway asserted from our electrophysiological analyses was also present at the molecular level, we quantified phosphorylated tau (pTau-231) in immunohistochemically identified mEC neurons (**Figure 6A**, **S5** and **STAR Methods**). We measured phosphorylation at the tau T231 site which has previously been identified as an early event locus for tangle formation in human brain, especially marking pretangles; and also shows elevated levels using mass spectrometry in S305N KI mice.^34,94–96^ Medial entorhinal layers 2 and 3 contain anatomically and molecularly distinct subpopulations, and each projects to specific hippocampal targets. L3 pyramidal neurons project directly to CA1 stratum lacunosum-moleculare through the monosynaptic temporoammonic pathway.^79,97–99^ Clusters of calbindin-expressing L2 pyramidal neurons (L2i, “island cells”) project to the SLM-Radiatum border, located between stratum radiatum and stratum moleculare, where they predominantly innervate CA1 interneurons.^74^ Reelin-expressing L2 stellate cells (L2o, ‘ocean cells’), by contrast, project to the dentate gyrus (DG) and CA3, reaching CA1 indirectly through the trisynaptic circuit.^73,77^ Based on these findings, we sorted mEC neurons into four groups: L2 reelin⁺, L2 reelin⁻/calbindin⁻, L2 calbindin⁺, and L3. We assigned the first two groups to a putative DG/CA3-projecting population and the last two to a putative CA1-projecting population (**Figure 6B**).

**Figure 6:**
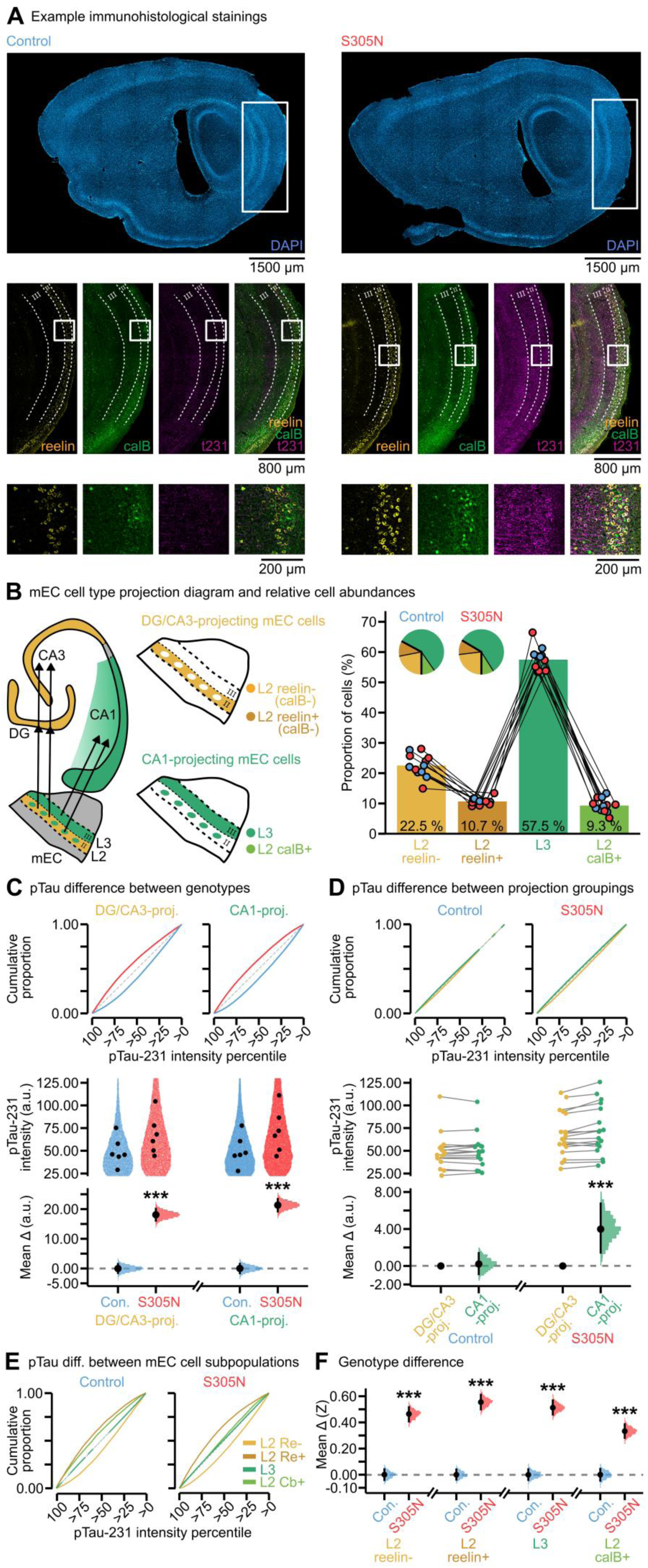
pTau mapping of molecularly defined mEC neurons corroborates bias in monosynaptic mEC→CA1 pathway vulnerability in an early tauopathy mouse model (A) Example of sagittal, immunolabelled sections of example control (left) and S305N KI (right) animals. Top row: whole brain slice DAPI immunofluorescence, with inset corresponding to the middle row zoomed images. Middle row: immunolabelled mEC sections for each antibody identifier (columns, denoted by bottom-right text), inset: bottom row zoomed images. Identifiers are in the bottom-right of each image (DAPI, Calbindin [calB], Reelin, phospho-tau-231 [t231], respectively. **(B)** Grouping of mEC layer 2 and 3 output nodes according to molecular subtype (left) and summary of cell proportions (right). Cells were grouped as DG/CA3-projecting (L2 reelin-, L2 reelin+) or CA1-projecting (L3, L2i). **(C-D)** Comparison of pTau burden between **(C)** S305N KI versus Control mice mEC cells for DG/CA3-projecting cells (left column) and CA1-projecting cells (right column) and **(D)** CA1- versus DG/CA3-projecting mEC cells for Control (left-column) and S305N KI (right column) mice. Top row: rank over-representation plot comparing pTau-231 intensities. Middle row: beeswarm plot showing cell-wise pTau intensities (small colored dots) and animal- **(C)** or section- **(D)** means (thick colored dots). Connected lines in **(D):** paired mean observations from the same brain slice section image. Bottom row: cell-wise **(C)** or paired section-wise **(D)** mean difference estimation as in the beeswarm plot above. **(E-F)** Comparison of pTau burden between molecularly-defined mEC projection cell node sub-groupings. **(E)** Shows rank over-representation plots of pTau burden for Control (left) and S305N KI (right) cells. **(F)** Shows mean difference (Cohen’s d)^80^ estimation comparing the S305N KI-minus-Control difference (y-axis) in pTau-231 intensities for each mEC projection cell node sub-grouping (x-axis). Thick coloured lines in (**C-D**, top and **E**) denote significant (p < 0.05) over- or under-representation (above or below diagonal grey dotted line). *** in (**C, F**): p < 0.001, bootstrapped resampled permutation test, with Bonferoni correction. *** in (**D**): p < 0.001, paired permutation test, with Bonferoni correction.

Consistent with previous work,^33,34^ pTau was higher in S305N KI mice than in controls in both projection-defined populations (**Figure 6C**). Importantly, in section-paired comparisons, pTau burden was greater in CA1-projecting than in DG/CA3-projecting mEC neurons. This difference was significant in S305N KI mice but not in controls (**Figure 6D**). These data supported the idea that the monosynaptic mEC→CA1 pathway is especially vulnerable to tau pathology.

We next compared pTau levels across the four molecularly defined populations (**Figure 6E**). Consistent with previous reports,^100,101^ reelin⁺ L2 neurons had the highest pTau levels in both control and S305N KI mice. Reelin⁻/calbindin⁻ L2 neurons, the most numerous L2 population in our dataset, had the lowest levels. L3 and calbindin⁺ L2 neurons had comparatively high levels. pTau was significantly higher in S305N KI mice than in controls in all four populations, and the genotype effect was largest in reelin⁺ L2 neurons (**Figure 6F**). L3 neurons showed the second-largest pTau burden versus controls and were also the largest in population size that we sampled (**Figure 6B**). Therefore, we suggest that they may disproportionately reflect changes in our reported LFP-based readouts. Together, these molecular data were in agreement with our LFP and single-unit results. They corroborated our assertion that CA1-projecting mEC neurons (L3 pyramidal cells and calbindin⁺ L2 cells) were the main source of disrupted mEC–hippocampal communication accompanying spatial memory impairment in this early tauopathy mouse model.

## Discussion

Using local field potential and single-unit recordings in the medial entorhinal cortex (mEC) and hippocampus (Hpc), we show that early pTau accumulation preferentially disrupts the direct monosynaptic (temporoammonic) pathway to CA1, which comprises mEC layer 3 and layer 2 island cells (L3/2i). Aberrant neural activity and spatial navigation deficits were associated with changes in theta-nested mid-gamma oscillations, an established readout of direct mEC input to CA1.^46,51,56–58,70^ Vulnerability of this pathway manifested as faster theta oscillations and divergent network flexibility, indexed by cycle-to-cycle changes in theta frequency, termed here “hyperinflexibility”. These changes were accompanied by pathway- and cell-type-specific perturbations, including altered firing rates, burstiness and spike–oscillation coupling. These single-cell changes were associated with faster theta cycles that tended to repeat the same frequency from one cycle to the next.

Faster theta in early tauopathy is consistent with human EEG and MEG studies reporting hypersynchrony, typically increased coherence, at the earliest stages, which may predict conversion from MCI to AD.^102–104^ In contrast, alpha (∼8–12 Hz) slowing has been reported in patients with AD.^102,105–107^ We propose that this slowing reflects later disease stages, when amyloid plaques, neurofibrillary tangles and neuronal loss are widespread. Consistent with this view, mEC lesions, which more closely approximate extensive neuronal loss, reduce both the frequency and power of hippocampal theta.^108^ Likewise, across mouse models of AD-like pathology at different stages of progression, theta frequency has been reported as slower, faster or unchanged.^25,27,84,109,110^ In-vitro patch-clamp recordings have also linked faster theta-range resonance properties to AD-related disruption of inhibitory tone in CA1.^25,84^ Such disruption of mEC-driven inhibitory influence – as we evidence here, would shift theta-organised excitability windows; manifesting a faster theta cycle frequency.^111,112^

Pathology progression was also associated with non-linear changes in mEC–Hpc network flexibility. We quantified flexibility as the probability that successive theta cycles switch between frequency ranges. Network flexibility is thought to reflect switching between computational modes as task demands change.^88,113,114^ Our data suggest that in early tauopathy, theta-related processing develops “hyperinflexibility”; tending to remain in a single mode. This ‘hyperinflexibility’ was pronounced during fast theta cycles and was associated with poorer navigation performance. Computational models suggest that inhibition is key to flexibly routing information to downstream readers, by silencing competing inputs and enabling rapid switching between gamma-timescale input streams.^88,115^ Because hyperinflexibility scaled with behavioural pathology severity, was accompanied by reduced inhibitory tone in CA1, and had correlates in direct L3 input, we speculate that this reflects pathway-specific changes that interfere with the dynamic parsing and integration of mnemonic encoding (mEC) and retrieval (CA3) streams.

In contrast to our findings, previous work in amyloid and APOE4 knock-in mouse models implicated disrupted CA3-to-CA1 input, reported by slow-gamma oscillations, which reflect the output of the trisynaptic loop^23,116–118;^ but see Vetere et al., 2026.^62^ This discrepancy may reflect the different pathologies these models were designed to capture. CA3–CA1 transmission failures in AD mouse models have been linked to amyloidosis and neuronal loss.^23,62,116,117^ However, in the rTg4510 model, which develops tauopathy without amyloid pathology, both pathways were affected.^25^

Our results indicate that at the early, pre-tangle stage of tau pathology modelled here, the direct pathway is more vulnerable. In support of this, Vetere et al. (2026)^62^ studied 3xTg mice at a stage preceding amyloid plaque accumulation and found that, although both pathways were affected at later stages, putative mEC layer 3 neurons showed earlier and larger reductions in CA1 theta coupling. Tau, amyloid and APOE4 may therefore impair different pathways,^119^ through effects on distinct neuronal populations and synapsembles,^120^ or through glia-mediated changes in signal transmission, possibilities that future work should address.

Differences in behavioural demands may also explain these discrepancies. In our study, network aberrations were most pronounced when mice relied on path integration and were only mildly detectable during cue-based navigation. Previous studies recorded mice navigating familiar real-world enclosures rich in sensory cues, conditions under which path integration deficits, and with them the vulnerability of the direct mEC–Hpc pathway, are likely to be masked. Task-dependent electrophysiological changes have also been reported in human EEG,^121,122^ underscoring the value of tasks with well-defined cognitive demands for clinical assessment.

Immunohistochemical analysis of pTau in mEC layers 2 and 3 further supported the preferential vulnerability of the direct pathway during early-stage, pre-tangle tauopathy. We subdivided layer 2 into Reelin+, Calbindin+ (Cb+) and Reelin-/Cb- neurons. Reelin-/Cb- cells were the largest layer 2 population in our sections (Figure 6B), in contrast to the ∼3% reported previously by Varga et al, (2010).^77^ In explaining this discrepancy, the Varga et al. study used qualitative (by-eye) approach to determining immunolabelling; whereas we used a quantitative approach notably guided by L2 “island” isolation.^74^ This difference may also be attributed to section orientation: we used sagittal sections, whereas the previous study used ventral horizontal sections. In our sections, Cb+ cells were more abundant ventrally than dorsally, with the lowest proportions at intermediate levels (**Figure 6A** and **S5B**), an uneven distribution also visible in the Allen Brain Atlas.^86^ We chose sagittal sections because they best match our recording sites, which were biased dorsally, matching the mEC origin of projections to dorsal Hpc.^123^ This allowed pTau distribution to be compared more directly with changes in neural activity. Consistent with previous reports that entorhinal Reelin+ neurons are among the earliest populations to be depleted in humans and mouse models of AD,^100,101^ Reelin+ layer 2 neurons had the highest pTau levels, followed by Cb+ L2 island cells and layer 3 neurons (**Figure 6E**). As our electrophysiological recordings and analyses were centred on mEC L2/3, we did not assess pTau levels in deeper mEC layers, namely L5 – but we did visually observe notable pTau levels here (**Figure 6A**). Within the mEC, L5 is a key recipient of CA1 input,^78,98^ and also sends direct projections from L5a to CA1 stratum lacunosum.^124^ Similarly, CA1-projecting L2i and L3 cells preferentially directly excite CA1 SL interneurons and SLM pyramidal cells, respectively^73–76^ Importantly, Layer 3 neurons are also the largest population in the L2/3 mEC circuitry. Thus, although Reelin+ neurons are the most susceptible to pTau accumulation, at the population level, layer 3 and L2i neurons are likely to have the greatest impact on mEC–Hpc network function at this early stage.

Within this direct pathway, Cb+ island cell influence on CA1 may be especially disrupted.^125^ Their putative targets, CA1 interneurons, showed the largest reductions in firing rate and burstiness, in line with Vetere et al. (2026).^62^ Mid-gamma-modulated CA1 interneuron activity also strongly predicted theta cycle frequency, which in turn was related to poorer navigation performance.

Together, these findings indicate that early pTau accumulation preferentially disrupts the direct mEC→CA1 pathway, with CA1 interneurons being particularly vulnerable. This disruption leads to accelerated, hyperinflexible theta dynamics and impaired navigation, especially when navigation relies on path integration.

## Acknowledgements

We thank Adnan Avdic-Belltheus and Hande Yuceer Korkmaz for technical assistance at the UK DRI at UCL.

This work was supported by the UK Dementia Research Institute, through UK DRI Ltd, principally funded by the Medical Research Council, by funding from the Cure Alzheimer’s Fund, as part of the UK DRI Grand Challenge Grant (J.K., K.D.). J.K. is a Wellcome Trust/Royal Society Sir Henry Dale Fellow (206682/Z/17/Z). M.B. is supported by the Wellcome Trust, grant 100154/Z/12/A.

## Author contributions

J.K. and C.C.W. conceptualised the project. J.K. developed the experimental design. M.B. developed the experimental methodologies. K.D. provided the mice. J.K. performed the surgeries. P.K., M.K., H.H. collected and processed the electrophysiological data. J.K., G.P. and P.M.C. performed the immunohistochemistry experiments. C.C.W. analysed the electrophysiological data. C.C.W., P.M.C and J.K. analysed the immunohistochemistry data. J.K. and C.C.W. wrote the manuscript, with contributions from P.K. H.H., P.M.C., K.D. and M.B.

## STAR Methods

### Resource Availability

#### Lead Contact

Further information and requests for resources and reagents should be directed to and will be fulfilled by the Lead Contact, Charlie Clarke-Williams and Julija Krupic.

## Materials availability

This study did not generate new unique reagents.

The *MAPT* KI mice described are available from RIKEN BRC (https://web.brc.riken.jp/en).

## Data availability

The electrophysiology dataset reported in this study is not yet openly available, as it is being used in ongoing projects. We welcome enquiries for sharing this as part of a collaboration, please contact. All code used will be made fully available upon publication

### Experimental model and study participant details

#### Mice

All procedures complied with the UK Animals (Scientific Procedures) Act 1986. They were approved by the Animal Welfare and Ethical Review Bodies (AWERB) of the University of Cambridge and University College London, and carried out under UK Home Office personal and project licences.

The study used 16 mice aged 14–17 months, in two groups:

- control humanized-tau MAPT wildtype knock-in mice: n = 8 (3 male, 5 female);
- humanized-tau MAPT^S305N;Int10+3^ knock-in mice (S305N KI): n = 8 (4 male, 4 female).

In each group, six mice were implanted in the mEC and two in the hippocampus. After implantation, mice were single-housed on a reversed 12:12 h light/dark cycle, with lights off at 09:00. Additional animals with hippocampal implants (Control: n=2 (both female) and n=1 S305N KI (male); were used, but only 2D environment recordings were performed. These were included for 2D analyses of spiking patterns (**Figure 3** and **S3**) only.

### Method Details

#### Surgery

Mice were anesthetized with isoflurane (1–2% in O₂) and given meloxicam (Metacam, 5 mg/kg). They were then chronically implanted with Neuropixels 2.0 probes [Steinmetz et al 2022]. After the skull was exposed, three miniature screws were inserted, and an anterior screw served as the ground and reference electrode. A head plate for VR head fixation was cemented to the skull.

For mEC recordings, a small craniotomy was made over the transverse sinus, 3.4 mm lateral to the midline. Probes were inserted 3.1–3.4 mm lateral to the midline and 0.4 mm anterior to the transverse sinus, angled at 6° in the sagittal plane, and lowered to a depth of 2.5–3.7 mm. For hippocampal recordings, probes were inserted 1.8 mm lateral to the midline and 2 mm posterior to bregma, and lowered to a depth of 3 mm. Probes were secured to the skull with dental cement.

After surgery, mice recovered in a heated chamber for 1–2 h and were then returned to their home cages. They received meloxicam (5 mg/kg) every 24 h for 72 h. Mice were given 1–2 weeks of recovery with ad libitum food and water before food restriction and behavioral training began.

#### Virtual reality setup and behavioral recordings

Head-fixed mice ran on a Styrofoam cylinder in a custom-built, closed-loop one-dimensional virtual reality (VR) environment. The virtual scene, generated in Unity, was displayed on two monitors in front of the mouse, angled at 90° to each other, and updated according to the animal’s locomotion. A rotary encoder read cylinder rotation and relayed it through an Arduino Uno (Encoder library v1.4.0) to a custom LabVIEW program (2018), which sampled position and licking at 50 Hz. Milk rewards were delivered through a plastic tube in front of the snout. A solenoid valve clamped the tube and, when triggered by a voltage pulse from LabVIEW, opened for 300 ms to release a single drop.

#### Electrophysiological recordings

Neural activity was recorded at 30 kHz with Neuropixels 2.0 probes using SpikeGLX on a separate computer. LabVIEW sent TTL pulses to the acquisition system so that electrophysiological and behavioral data could be aligned offline.

#### One-dimensional virtual navigation task

Head-fixed mice were trained to navigate to a reward location on a 4 m linear virtual track. Training began on a cue-rich track (“cue-based” sessions), and mice were then tested in path integration (PI) sessions. Of the 8 Control and 8 S305N KI animals that underwent cue-based navigation tasks presented here, 1 and 2 respective animals did not proceed to the path integration trial due to inadequate locomotion activity in the task.

##### Habituation and pretraining

For the first 2 days, mice freely explored the cylinder, head-fixation bars and reward spout. Over the following 1–3 weeks, they were habituated to head fixation and trained to run on the cylinder. During this period the screens showed a uniform dark background and soymilk rewards were delivered frequently to encourage locomotion. Head-fixation duration was increased progressively from 1–2 min to 20 min. Pretraining ended once mice ran 4 m in < 30 s and reliably consumed rewards.

##### Cue-based training

Mice were then trained on the cue-rich track. Each session comprised 3–4 trials of 20–25 laps. At the end of each lap, mice were teleported back to the start of the track, and the screens went dark for 2 s (inter-lap interval). Trials were separated by 2 min of dark screen (inter-trial interval). A reward was delivered at 2.5 m on every lap. Over 1–2 weeks of training, mice slowed down before the reward location and licked predominantly before it (anticipatory licking), indicating that they had learned the reward position. Training ended when anticipatory licking had been stable for at least 2 consecutive days, as judged by an experimenter blind to genotype.

##### Path integration sessions

Each PI session consisted of five trials: baseline-baseline-PI-PI-baseline. Baseline trials consisted of the original, cue-rich track; and PI trials consisted of the baseline track with visual cues removed between 1.5 and 3 m (dark uniform background). For all analyses of “Path integration” trials as presented, only the two PI trials were used.

### Real environment recordings

After each VR session, mice were recorded while freely foraging in a square open-field arena with 0.5 m walls (1 × 1 m for mEC-implanted mice, 0.5 × 0.5 m for hippocampus-implanted mice). Two infrared LEDs mounted on the head were tracked by a custom LabVIEW program to obtain the animal’s position (x, y) and head direction. Position was sampled at 50 Hz and electrophysiological data at 30 kHz. LabVIEW sent TTL pulses to the acquisition system so the two data streams could be aligned offline.

### Spike sorting

For each session, RE and VR recordings were concatenated and spike-sorted with Kilosort 2. Units were then curated with a custom Python script or with Bombcell.^126^ All automatically classified units were inspected manually to remove false positives and recover false negatives.

### Histology

At the end of the experiments, mice were given an overdose of pentobarbital and transcardially perfused with PBS followed by 4% paraformaldehyde (PFA). Brains were post-fixed in 4% PFA for ≥ 24 h and cut into 30–50 µm sagittal sections. Probe tracks were identified by immunostaining for GFAP. Sections were permeabilized in 0.25% Triton X-100 in PBS and blocked in 5% normal goat serum in 0.1% PBS-T. They were then incubated with rabbit anti-GFAP (1:500) followed by goat anti-rabbit IgG (H+L) Alexa Fluor 568 (1:500), both diluted in blocking solution.

### Histological processing of mEC sections for shank reconstruction

For mEC-implanted animals, brains were sagittally sliced at 30 um thickness. Sections were stained with GFAP and DAPI antibodies as previously described (Krupic et al 2018). Sections were imaged using the Zies software, which allowed scale bars to be overlaid. Using these scale bars and the known measurements of the shank probes, we were able to overlap graphical shank readouts to aid and check our shank group layer assignment pipeline.

All visible shanks were confirmed to be implanted in the mEC; though in the case of 2 shanks (from two different animals), only 3 of the four shanks were visible. For these undetected shanks, the shank number was assigned based on the estimated medial-lateral positions of the other three visible shanks; and known positioning in the other animals where all four shanks were identified. Having confirmed these anatomical recording sites, we proceeded with electrophysiologically-guided mEC layer mapping (see below).

### Histological processing of Hpc sections for shank reconstruction

For Hpc implanted mice, brain sections were coronally sliced at 30 um thickness and stained with the Nissle antibody as previously described.^127^ The depth axis of the sections was perpendicular to the medio-lateral direction that the four shanks were orientated, thus typically all four shank tracks could be visible in a given section. For each animal, the section which best showed the trajectories of all four Neuropixels 2.0 shanks was selected for electrophysiologically-guided subfield layer mapping (see below).

## Statistical analyses

All analysis was performed in Python 3.12.4. Throughout the analysis presented here, we consistently applied two complementary statistical frameworks for pairwise comparisons: (i) parametric ANOVA or ANCOVA models for group main effects (unless explicitly stated), using the statsmodels.api and statsmodels.formula.api.ols Python packages; (ii) non-parametric mean difference estimation (MDE) with bootstrapped resampled permutation-based significance testing (using a custom-made Python module; see below section). In both instances and where appropriate, the influence of covariates (animal identity, 1D session-type, locomotion speed, and other continuous covariates explicitly stated) was controlled for as follows. For animal identity, data was bootstrapped (N random samples per animal, with replacement) prior to parsing through the statistical pipelines. Bootstrap N used was:

- 1938 for lap-wise behavioural analyses (the animal-wise maximum number of laps) (**Figure 1D**, **S1A**, **S1B-bottom**, **4I**)
- 10 for all session-wise analyses (**Figure S1B-top**, **2D-E,H-left**, **3J**, **5C,F**)
- 10000 [parametric] or 1000 [MDE] for non-PSD oscillatory (e.g., cycle-based or windowed) analyses (**Figure 2F-right**, **G-right**,**J**, **4D-H**)
- 681, 497, 143, 78, 78, 116, 37 and 28 (animal-wise maximum number of cell groupings; numbers respectively follow the order mEC-L2-PN,…,Hpc-L3/2i-targeted-IN corresponding to that in **Figure 3C**) for electrophysiological cell-wise analyses (**Figure 3D, L, S3F, G-bottom, S3H, 5E, 6B, D**). For **Figure 3I, S3G**, 5G-top, 6C-top, 6D-top and 6E (over-representation plots), a N-times-100 bootstrap was used to simplify the otherwise convoluted resampling requirement.
- 4889, 2112, 10840 and 1855 for immunohistochemically-identified L2 reelin-, L2 reelin+, L3 and L2 calB+ cells, respectively (animal-wise maximums), as in Figure **6E-F**.

In ANOVA and ANCOVA models, all other categorical and continuous covariates were included in the model formulas. This was similarly implemented for partial correlation analyses, using the Python pingouin.partial_corr function (**Figure 2L, 5I**). For mean difference estimation-based statistical analyses, additional categorical variables (1D-session type only) were controlled by performing a pre-bootstrap operation prior to the animal-based bootstrap; and for continuous variables (locomotion speed) and where appropriate, a speed-controlled difference estimation modification procedure was used (detailed in the section below). For all MDE analyses, a first-level resampled (n=100) bootstrap approach was used to average out variation in MDEs related to bootstrapping.

### Mean Difference Estimation (MDE) and variants

Effect sizes and statistics of paired and unpaired data were presented using Garner-Altman (“Mean Difference Estimation” [MDE]) plots, which are the most extensive approach for effect size visualisation.^128–130^ To estimate the effect sizes of unpaired observations from distributions *A* & *B*, the empirical mean difference is first calculated:

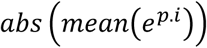

The group mean difference *Δ* is then subtracted from a series of null mean difference estimates, obtained by shuffling the group labels and then bootstrapping (n=5000, unless stated otherwise) from each of the shuffled distributions. Note that this bootstrapping procedure is distinct from the higher-level bootstrapping procedures described in the section above. This shuffling operation was repeated 1000 times; each null difference was subtracted from the empirical mean difference, *Δ*, to obtain a probability distribution estimate of the true mean difference. The 2.5th and 97.5th percentiles were taken as confidence intervals from this distribution (plotted as a thick black line). Significance thresholds denoted by asterisks (e.g. ***) on the MDE plots were obtained by taking the percentile corresponding to the null-difference value (in all our cases here, 0) as the p-value; and then applying correction for multiple comparisons where applicable. Paired mean difference estimation plots were computed in a similar fashion whereby for each shuffle, paired labels were randomly swapped or preserved with equal chance. To control for locomotion speed influences on fine-timescale oscillatory metrics, a modified difference-estimation approach was applied (**Figures 2F-right, G-right, J, 4D, G-H**). First, pre-bootstrapped (as above) data points across all animals (including both genotypes) were used to define 20 equally-populated percentile bins. Iterating over these speed bins, the MDE distributions were calculated, as outlined above. The entire mean difference estimation distribution was then obtained by taking the average of these distributions, which was weighted by the proportion of data points observed in each speed bin. In some cases, it was necessary to convert the metric units of the MDE into a normalised form to obtain a standardized effect size MDE (i.e. Cohen’s d) (**Figure 3D, S3H**). Here, the metric values were simply z-scored prior to the first-level bootstrap; and the rest of the procedure was implemented identically as described.

### Over-representation plots

To compare genotype or layer differences of ordered cumulative distributions, we used value- or rank-over-representation plots. Value-based over-representation plots (**Figure 1C** and **5G**) define canonical cumulative distribution curves corresponding to the raw value of the distribution-metric (low-to-high, x-axis). Rank-based over-representation plots (**Figure 3I, S3G**-top, 6C-top, 6D-top and 6E) define cumulative distribution curves according to lower-bound percentile thresholding (high-to-low, x-axis). In either case, the curves plotted show the proportion of samples represented for that label across all label observations (y-axis) for a given value- or percentile-threshold (x-axis). To test the significance of the over- or under-representation along the obtained curve, we computed for each label a series of 1,000 “null curves” by repeatedly shuffling the group labels of all cells (using the randomly assigned labels corresponding) and taking the curve as before. Significance thresholds were then defined by taking the 0.5th and 99.5th-percentiles along this shuffle-wise null-curve matrix (i.e. 99% CI). Where the real curve “escaped” from these lower- and upper limits, significant under- or over-representation was respectively asserted; this being plotted as a thick bold lines. Data used for all these analyses were initially bootstrapped to control for animal-related biases.

### Power Spectral Density (PSD)

Power spectral density (PSD) of LFP and IMF signals was estimated with the scipy.signal.welch function, using a Hann window. To provide greater frequency resolution at lower frequencies, PSD curves were calculated over successive frequency ranges using frequency-specific segment lengths, corresponding to resolutions of 0.05 Hz (0–1 Hz), 0.25 Hz (1–10 Hz), 1 Hz (10–100 Hz), 25 Hz (100–200 Hz), and 50 Hz (200–500 Hz). The resulting spectra were concatenated across frequency ranges to obtain the final PSD estimate.

### Oscillatory decomposition of LFP signals

We used the tailored masked EMD algorithm (tmEMD) to converge to a faithful set of mode-mixing-optimized mask frequencies that also respected between-animal consistency in the spectral properties of the extracted IMFs.^69^ The tmEMD algorithm was trained separately on LFP signals recorded from the mEC or Hpc. For each instance, each animal with the associated region implant contributed two LFP signals recorded from the 1D and 2D environment. The recording session used for each animal was taken as the median date of all animal recording sessions. Within these sessions, a single LFP reference channel was nominated, corresponding to that with a PSD curve whose Euclidean distance was closest to the channel-wise PSD median; and also ensuring that the PSD of this channel fell between the interquartile range of all PSDs channels and session-wise PSDs; otherwise, the next-closest-to-median date was selected and so-on. Within these nominated recording session traces, we defined a 5-minute [sliding] window with theta (6–9 Hz) power closest to the window-wise median. This process gave animal- and session-wise windowed-LFP traces, which were the inputs to the tmEMD algorithm, initialised as described elsewhere [Clarke-Williams et al., 2024]. Following the completion of the algorithm, each set of iterated mask frequencies was given a score, defined as the mean of its mode-mixing- and consistency-ranks. The set of mask frequencies corresponding to the best score (i.e. yielding low mode mixing and high across-animal-consistency) was then used to define the region-tailored mask frequencies (**Figure S2A**). The obtained optimized masking frequencies (in Hz) were: [300, 80, 22, 11, 6.5, 3.5, 1.0, 0.2, 0, 0] and [300, 80, 32, 8.25, 4.0, 1.75, 0.6, 0.2, 0, 0] for mEC- and Hpc-implanted animals, respectively. These mask frequencies were then used to run mEMD on LFP reference channels corresponding to putatively identified mEC L3 and Hpc CA1 Pyr. resulting in 9 oscillatory signals (Intrinsic Mode Functions, IMFs) (**Figure S2B-C**). For each of these extracted IMFs, the instantaneous amplitudes and phases were computed to be used for our analyses. These were calculated via the analytical signal derived from the Hilbert transform (scipy.signal.hilbert) from which the absolute values (numpy.abs) and angles (np.angle) were taken to give the instantaneous amplitude and phase time series signal. Whenever referring to phase values, we used a 0 – 2π (0° – 360°) range; where 0 – π (0° – 180°) = peak-descending-to-trough; and π – 2π (180° – 360°) = trough-ascending-to-peak. All masked-EMD-based tools were run using the emd 0.2.0 Python package (https://emd.readthedocs.io/en/stable/). The mEMD algorithm is available at: https://doi.org/10.5281/zenodo.10351412.

### Theta cycle detection and selection criteria

To detect oscillatory cycles from the extracted (theta) IMF signals, we calculated the PSD of the IMF signal and defined the main frequency of the IMF as the frequency value corresponding to the PSD peak. We iteratively widened the area-under-curve (AUC) of the PSD, each time selecting the slower-than- or faster-than-main frequency value to widen the range according to the frequency with the higher power until the AUC covered by this frequency range reached 99% of the total AUC, defining the valid frequency range. Theta cycles were detected trough-to-trough. Oscillatory cycles were identified from the IMF using an ordered sequence of phase-defining features corresponding to troughs (t), ascending zero-crossings (azc), peaks (p), descending zero-crossings (dzc). These four phase instances define the canonical progression of one oscillatory cycle; and for each of these, all such instances were detected. Next, candidate cycles were identified by the indices of the phase instance type defining the start of the cycle [troughs, unless specified otherwise]. For each candidate cycle, the immediately following phase instance types relative to the cycle start index were identified. If the order of these phase instance types followed the correct canonical progression [for trough-to-trough cycles: t_i_ → azc_i_ → p_i_ → dzc_i_ → t_i+1_ → azc_i+1_], the cycle was parsed as a valid cycle, where these six edge-type indices were stored. The mean instantaneous locomotion speed corresponding to the trough-to-trough edges of each valid cycle were calculated and stored. The frequency of each cycle was calculated as the inverse of its trough-to-trough period. If this frequency was within the valid frequency range specified as described above, this cycle was considered valid (otherwise discarded). Contiguous sequences of valid cycles were identified by linking adjacent cycles whose trough-boundaries occurred consecutively in time, producing a cycle-wise number-in-chain vector that was stored for downstream analyses. For all theta-cycle-based analyses (**Figures 2, 3, S3, 4, 5**), cycles occurring in a chain of less than 8 cycles, or with locomotion speeds less than 2 cm/s, were ignored. Where multiple cycles were used as datapoints, (either as 11.5-sec windows for TCT calculations (**Figure 4**); or successive pairs (**Figure 5**), the speed-criterion was tweaked where all cycles needed to have speed of at least 2 cm/s for the entire subset of cycles to be used; and with the chain-based criterion also enforced as before.

### Phase-amplitude Modulation analyses

Theta-phase-amplitude-modulation curves (**Figure 2G**, left) were obtained for a given supra-theta (fast-, mid- or slow-gamma) oscillatory signal as follows. The supra-theta instantaneous amplitude signal was first z-scored across the whole session; and the theta instantaneous phase signal was binned into 32 equally-spaced phase bins (spanning the 0–2π range). Iterating over corresponding detected and filtered theta cycles (as described above), the mean of the z-scored amplitude signal within each cycle-strained phase bin was calculated, producing a [cycles x nPhaseBins] matrix. The cycle-wise mean of this matrix produced the phase modulation curve (which was twice-concatenated for visualisation purposes only). To calculate cycle-wise phase modulation scores, the phase bins corresponding to the highest- and lowest-amplitudes of this mean modulation curve were taken, ensuring that the lowest-amplitude phase centre was at least π/2 radians from the highest-amplitude phase point. Using these two phase bin indices, the cycle-wise phase modulation scores were obtained by sampling the cycle-wise amplitudes corresponding to these indices, and subtracting them (highest-sampled minus lowest-sampled). This cycle-wise resolution permitted speed-controlled difference estimation as shown in **Figure 2G**, right). Supra-theta modulograms (**Figure 2I** and **Figure 5F**) were obtained in a similar fashion; where a supra-theta spectrogram was used instead of the instantaneous amplitude signal. Here, the supra-theta signal was defined as the sum of all supra-theta IMFs (i.e. all those faster than theta IMF; see **Figure S2B-C**). The spectrogram of this supra-theta signal was then computed using a set of complex Morlet wavelets (scipy.signal.morlet function in Python) with main frequencies from 12 to 200 Hz, with 1-Hz intervals up to 100 Hz and 5-Hz intervals up to 200 Hz. This [frequency x time] spectrogram was then z-scored for each frequency, and the modulogram (cycle-wise (**Figure 2I**) or pre-cycle-averaged (**Figure 5F**, detail in later section)) was computed using the same phase binning procedure as outlined. Frequency-wise phase modulation score curves here were calculated as before, with frequency-wise curves obtained from the rows of the modulogram.

### Theta phase shift definition

For both mEC- and Hpc-layer mapping, we defined theta phase-shifts relative to a reference channel [refCh] as follows: (1) Apply masked EMD using mask frequencies derived from tmEMD (detailed above) to extract a theta signal. (2) To this theta signal, calculate its instantaneous amplitude signal and also detect cycles (as above). (3) Calculate the mean amplitudes of each detected theta cycle (trough-to-trough) and identify the top 50% of cycles according to their amplitudes. (4) Theta-triggered-average: Calculate the average LFP signals of other channels across the shank relative to the descending zero-crossings of the amplitude-filtered refCh cycles. (5) Define the phase shifts relative to refCh. Calculate the instantaneous phase of the triggered signals, and use the zero-time reference to define each signal’s phase. Take the absolute value of the difference between this value and that of the refCh (by definition, pi/2 radians) as the relative phase shift.

### Waveform-based classification of Principal and intraneuronal cell types

We used average spike-waveform data to classify recorded cells into putative principal (excitatory) or interneuronal (inhibitory) cell types. For each cell, the average spike waveform over all channels was first calculated; by averaging 1000-subsampled spiking events, referencing from ± 1.33 ms [40 samples at 30 kHz] between each spiking event (the ascending zero-crossing proceeding the trough; see earlier spike detection and sorting section); and taking the mean signal waveform. The channel with the highest absolute-maximum waveform amplitude was selected to define the cell’s spike waveform; and saved for further anatomical characterisation (mEC→Hpc L2/3 circuit model groupings, as in **Figure 3B-C**). We ran the same cell clustering pipeline separately for mEC- and Hpc- datasets as follows. The waveforms of each cell were first normalised by dividing by the absolute maximum value, to construct a [nCells x time] feature matrix of spike waveforms. For each cell, if the mean of its Pearson correlation coefficients against all other cell waveforms was below 0.25, it was discarded and not considered here or in any analysis presented. To the remaining (vast majority of) cells, Principal Component Analysis (PCA) was applied to this feature matrix and the first 3 waveform-PCs (which explained 88.7 and 85.6 % of variance in mEC and Hpc, respectively). The PC transform was then used to define a feature matrix (down-sampled by a factor of 20 for high-count mEC cell cohort for computational efficiency to define the embedding only); which was projected onto 2-dimensional space using the Uniform Manifold Approximation Embedding (UMAP) algorithm (umap Python toolkit), defining the nearest neighbours (perplexity) parameter as 10% of the total number of cells. To distinguish putative PNs from INs, we applied the DB-scan clustering algorithm (sklearn.cluster.DBSCAN Python module) to this two-dimensional embedding. Here, we iteratively tested varying epsilon parameters (maximum within-cluster distance) within a sensible range until only two clusters plus an ignored [-1] cluster were detected (epsilon ranges (0.2 – 0.7) and (0.2 – 0.9) for mEC and Hpc, respectively). Cells falling into the unlabelled cluster were labelled as unclassified; and those in the remaining two clusters were assigned PN or IN according to wider waveform properties and lower mean firing rate as PNs; and the inverse for INs (**Figure 3A**).

### Phase-preference-label definition (used in mEC L3 LFP reference channel algorithm)

To guide the completion of mEC L3 LFP reference channel assignment, we used the spike-theta-phase preferences of populations of Principal cells corresponding to each shank-depth-group (up to 8 active shank-depth-groups per shank);^131^ and binned these histograms using 32 equally-spaced phase bins, producing mEC-PN-subpopulation-wise phase preference histograms (PPHs). Cells that fired less than 200 spikes did not contribute to these histograms. In the mEC L3 LFP reference channel selection algorithm described in the below section, each PPH was given a phase-preference-label, as follows. We first defined a simple phase-preference-label function that converted a phase-value to a phase-preference-label in a two-stage process

1. Wrap the phase such that 4/3π (240°), the asserted L2→L3 phase-preference transition edge (see next section), was the start-phase (i.e. 240° → 0°; 241° → 1°, etc.).
2. Output the phase-preference label as “peak-preference” or “trough-preference” if this wrapped phase value is between 0–165° or 165–360°, respectively.

Note: we use the term “wrapped” for the remainder of this section to refer to the same procedure in (1) of the above function. PPHs from each shank-depth-group were then parsed through the following algorithm to determine and measure the overall PN theta-phase preference distribution being either “trough-coupled” [L2] “peak-coupled” [L3]:

1. Concatenate the histogram so it spans the 0 - 4π range
2. Identify peaks of the histogram within 0 - 2π (where edges are valid). If only a single peak is present, simply parse this peak-sampled phase value to the phase-preference-label function to define the phase-preference-label; and finish the algorithm. If multiple peaks are detected, continue.
3. Use the two distribution-peaks with the highest cell-counts to define two phase-distribution modes. Use the phase-preference function to determine the phase-preference-labels of these two distribution-peaks.
4. Identify two distribution-troughs [within 0–4π] corresponding to the between- and outside-phase space covered by the two peaks, taking the lowest-density distribution-trough if multiple are detected.
5. Define two phase windows corresponding to the two distribution modes [identified in (3)] in the concatenated histogram, using distribution-troughs as window boundaries. Define a third phase window corresponding to “ignored” phase space; which is the phase space between trough points not separated by a peak.
6. Considering only phases of the two mode distribution ranges, compute the a density-weighted vector of phase-preference-labels. Count the number of peak- and trough-preference labels (nPeak, nTrough).
7. Take the most-popular phase-preference label here. If there is an equal-number of trough-preference and peak-preference labels, define the label as “unbiased”. Concurrently, compute the peak-preference score as: (nPeak-nTrough) / (nPeak+nTrough).

If less than 10 cells were available for the shank-group histogram, the phase-preference-label was given as “unassigned”; and the peak-to-trough preference score as 0. This function thus provided two outputs: a phase-preference-label [“peak-preference” / “trough-preference” / “unbiased” / “unassigned”] and the peak-preference score [-1 to +1]; which were used in the full mEC L3 LFP reference channel assignment algorithm described in the next section.

### Assignment of mEC L3 LFP reference channel

To select a putative L3 reference channel for mEC-implanted animals, we designed a semi-supervised pipeline to nominate a reference channel that was guided by two key electrophysiological metrics to guide layer assignment decisions: spike-theta-phase preference of principal cell populations within a shank-depth group, and relative theta phase shifts between channels (each defined as outlined in the above sections). Using these metrics, we relied on the following starting assumptions:

(i) for every recording day for all animals, at least one active recording site was anatomically located to mEC L3;
(ii) the theta-phase shift between mEC L3 theta is:^50,59^

- “phase-aligned” (< 45°) with mEC deep-layer (IV+) theta
- less than 90° phase-aligned with mEC L2 theta
- “phase-reversed” (> 135°) with mEC L1 theta

(iii) PN spike-to-L3-theta phase preference of L2 PNs is biased towards theta trough ranges [45°-240°]; and L3 PNs to non-intersecting peak ranges – and more constrained within this range versus L2 PN’s trough range^50^
(iv) there is negligible within-layer theta phase shift along the mediolateral axis of mEC layers^132^
(v) moving in the dorsal-ventral direction along a shank, layer transitions follow the superficial direction (i.e. L3→L2→L1 and never L1→L2→L3)^62^

We deemed these assumptions to be valid based on visual inspection of anatomical cross sections of shank tracks (**Figure 2A** and **S3D-E**) and consultation with relevant literature.^50,59–62,132^ Next, for each 2D environment recording-session, we defined two initial reference channel types:

- “max”: A universal reference channel (common to all shank-depth groups): defined as the channel with the maximum narrow-band theta (6–9 Hz) power; ensuring that this reference was a “good” channel be visually comparing its LFP and PSD with other channels.
- “local”: A channel corresponding to the approximate half-way distance along the shank-depth-group; whereby channels within 3-5 eights of along the shank-depth-group-distance were considered; and the one with PSD closest to the median of all PSDs from the shank-depth-group was taken as the reference channel.

From here, two initial metrics were computed for each shank-depth-group:

- Theta-phase-shift values: using local shank-depth-group reference channels, relative to all other active shank-depth-groups; which together defined a pairwise shank-depth-group theta-phase-shift matrix (“phase-shift-matrix”).
- Theta-phase-preference histograms (PPHs): using Principal neurons classified as described earlier; using both max- and local-reference theta signals, obtaining two histograms per shank-depth-group; each of which were subsequently parsed through the phase-preference-label algorithm (above section) to also give the phase-preference-label and peak-preference score.

Inspecting the histological sections of shank tracks, any active shank-depth-groups deemed to not be located in the mEC (n = 0) upon anatomical inspection were not included. As of time-of-writing, some animals (n=4) remained alive for use in other experiments, so, in the absence of histology, were assumed to also all have mEC-located shanks. Next, we applied the following selection algorithm:

1. Combine all metrics across recording sessions:

a. Compute the average phase-shift-matrix for pairwise combinations of shank-depth-groups
b. Sum the max- and local-theta-referenced cell-phase-preference histograms over recording sessions to define a single max- and local-referenced histogram for each shank-depth-group.
2. Check if a phase reversal is present:

a. If none of shank-depth-group pairs show a phase-reversal as defined, proceed to (4).
b. Otherwise, proceed to (3).
3. Check that a “reliable-L3” reference(s) is available.

a. Define “putative-reliable-L3” references as shank-depth-groups where the phase-preference-label (defined in above section) for max- and local-theta are both “peak-preference” [L3 signature].
b. If there are no putative-reliable-L3 references here: a L3 reference cannot be reliably assigned for this animal. Finish the algorithm.
c. If there are:

i. ensure that the maximum phase-shift between these channels is less than 90°. If this is the case, continue to (d). Otherwise, a manual assertion is to be made - continue to (cii).
ii. Group the channels into two phase-aligned groups, where each channel is assigned to a group based on its closest phase alignment with either of the two most-reversed (largest pairwise phase shift) putative-reliable-L3 channels here. Note that this operation by definition will always be inclusive and non-overlapping, producing two distinct sets of shank-depth-groups (“A” and “B”).
iii. Overlay these channel group sets onto anatomical sections and decide which group corresponds to L3; and the other L1. Note: this was the case for two animals and in both cases, the decision was very obvious when looking at the anatomical overlays. Label the L1 channel groups as “L1”; and continue to (d) with the other, now-asserted “reliable-L3” shank-depth-groups.
d. Iterating over all putative reliable L3 channels, fetch the phase-shifts relative to all other shank-depth-group local channels. For each of these “non-L3” channels, if at least one phase-reversal is present, assign this shank-depth-group to “L1”; otherwise it is temporarily classified as “L2+”.
e. Check for labelling disagreements in (d) between putative-reliable-L3 references. If a shank-depth-group is seen in both “L1” and “L2+” buckets; this shank-depth-group is removed from both buckets and labelled as “unassigned”.
f. Continue to (5) with the “L2+”-labelled shank-depth-groups (which include putative-reliable-L3).
4. If no phase-reversal was present (step 3): assert that all shank-depth-groups are in L2 or L3; and use the spike-theta-phase-preference-label (outlined in the above section) to assign shank-depth-groups as L2 or L3, using the max-theta reference channel (assuming this to be phase-aligned with true-L3 theta). Finish the algorithm.
5. If a phase-reversal was present (step 3); using the available putative-reliable-L3 reference(s):

a. If there is consistent theta-phase-preference-label agreement between the max- and local-theta references for all reliable-L3 references, go to (4) where the assumptions here are upheld.
b. Otherwise assert “no reliable L3 present”; and temporarily assume that the max-theta channel is L3-aligned; and assign L2 or L3 as in (4) using the spike-theta-phase-preference-label function. Finish the algorithm.

Following the completion of this algorithm, either: *(i)* No phase reversal was present and L2 and L3 labels could all be reliably assigned (n=10 animals; including all those with no histology available); *(ii)* A phase reversal was present, but at least one reliable L3 (***) reference was available, based on max- and local-reference agreement of theta-peak firing preference; corroborated by anatomical overlays (n=2 animals); *(iii)* No reliable L3 phase references are available ((5b); n=0 animals). From here, L3 reference channels used in oscillatory analysis (denoted as “mEC”) were chosen for each recording day by selecting the reliable-L3 reference channel corresponding to the shank-depth-group with the highest number of local-theta-peak-coupled Principal cells; and with a peak-to-trough-preference score of > 0.5, if multiple were available; and excluding the most-lateral shank (this latter selection criterion never needing to be enforced).

### Assignment of LFP reference channel (Hpc-implanted animals)

To map the recording sites along the shanks to anatomical sub-layers of the Hpc for both LFP reference channels (**Figure 2B**) and later for mEC→Hpc circuit groupings (**Figure 3B**), we leveraged previously established electrophysiological properties along the hippocampal manifold characterized by laminar signatures related to theta oscillatory activity.^63–66^ As sleep sessions were not conducted for these protocols, sharp wave-ripple events were seldom and were not used in our procedure. Note that our assertions here did not require the spatial resolution accuracy gain that would be yielded if sharp-wave ripples were to be used.^66^ We first sought to identify putative CA1-Pyramidale layer (Pyr.) and hippocampal fissure (h.f.) channel reference points for each of the four shanks. Here, we used screening recording sessions (in the 2D environment), where for each shank at a time, all shank-depth-groups were recorded supplying a complete laminar profile of LFP activity. Computationally, this involved a few key stages:

1. Calculate the PSDs of every channel across the shank. Define the narrow-band theta power of each channel as the sum of the PSD between 6-9Hz.
2. Identify “bad” channels to be ignored for the rest of the pipeline and downstream analysis. Order the channel theta power vector according to its laminar organisation. Calculate the rolling median of this laminar theta power profile, using 5 rolling samples per calculation. Define an inclusion threshold envelope as this laminar vector ± 0.5xSD of this rolling median. Discard channels whose raw theta power is outside these inclusion bounds.
3. For these remaining channels, take the channel with the highest theta power as the h.f. reference.
4. Calculate the theta phase shifts relative to the h.f. reference channel (described in the above section). To simplify the unnecessarily high spatial resolution offered by Neuropixels 2.0 recordings, (where 48 channels span a distance of 360 μm per shank-depth-group (8 depth groups per shank); and to match and compare more simply our mapping assertions to the same spatial resolution as published,^66^ channels used in the triggered averages here were down-sampled such that, for each shank depth group, the estimated between-channel distance was 45 μm (i.e. 8 channels per shank-depth-group).

Here, we asserted: (i) the channel with the maximum theta power corresponded to the hippocampal fissure (h.f.);^63–65^ (ii) moving in the dorsal direction from this location, channels with an absolute theta phase shift value of at least 3π/4 radians could be considered as a Pyr. reference;^64,66^ (iii) the distance between the h.f.-to-Pyr. reference channels should be between 300–800 μm (this larger distance window edge was to allow for the fact that variation in angle of penetration of shanks will yield biases towards over-estimating between-subfield distances versus subfield-perpendicular distances from brain atlases).^86^ Applying these constraints to filter for candidate Pyr. channels, (if any) the channel with the minimum distance from the h.f. was taken as the Pyr. reference (note this is lower-bounded to 300 μm). Based on previous work,^66^ this final filtering decision was deemed more suitable than using theta power. This resulted in each shank having a putative h.f. reference channel and, in most cases, a putative Pyr. reference channel. These reference points were used to guide the scaling of a shank overlay graphic onto the selected anatomical section (**Figure 2B**). From here, the position of putative Dentate Gyrus Granulare layer (Gr.) reference channels could be estimated based on the anatomical overlay, meaning that an additional putative Gr. reference channel [“DG”] was assigned to each shank (used for **Figure S3G**). These assertions were later used to aid mEC→Hpc circuit groupings (see end of this section). While these shank screening recording sessions used here would record from all 8 active shank group depths, in the experimental recordings, due to technical constraints of Neuropixels 2.0 allowing recording from up to 8 groups at a time chosen from any of the four shanks, a mix of depth groups across the four shanks would be taken. As a result, identified putative Pyr. and Gr. reference channels may not have been recorded during the VR session, and were thus removed from the analysis. The remaining, single Pyr. and Gr. channels were selected according to the following ordered list of satisfaction criteria. (1) both references are available and on the shank; (2) both references are available but not on the same shank; (3) one or both of the references are not available, but the most proximal available reference(s) are within 50 μm (shallower or deeper); and theta-phase-shifted by no more than π/4 radians of the originally-assigned reference channel on the same shank (for multiple shifted references, take the one with the lowest phase-shift). In the case that a condition was satisfied by multiple reference channels from different shanks, the shank whose trajectory was closest to the most dorsal point of the suprapyramidal (upper) DG blade was included. There were no cases where none of the conditions were satisfied.

### mEC→Hpc L2/3 circuit model cell grouping assignments for mEC cells

To distinguish putative mEC L2 and L3 cells recorded across Neuropixels 2.0 shank probes, we designed a classification algorithm that was based on the assumptions and phase-preference-label function as explained in the mEC L3 LFP reference channel assignment section (above). We used the assigned mEC L3 LFP reference channels for PN theta-phase-preference histograms (PPHs), constructed as laminar profiles using sliding windows (360 μm, with a channel-by-channel interval, 7.5 μm approx.) along the shank. This produced [depth x phase-bins] PPH matrices as visualised in **S3A** and **Figure S3D-E**, bottom-right). Each distance-wise row of these matrices contained a PPH, derived from the corresponding cell-wise phase-preference values. To this vector, we took the median of these L2/3-phase-preference-boundary-wrapped phases (see above), assigning a peak-preference (L3) or trough-preference (L2) label for each shank-depth-window-centre. Note that these labels were designated to window centres but comprised contributing cells from ±180 μm relative to this centre-distance. We next estimated putative boundaries for the L2 and L3 labels, based on assumptions described in the mEC L3 LFP reference assignment section, and applied separately to each shank-wise laminar L2/3-labelled vector:

1. Attempt to identify shank-depth-distance boundary ranges of L2- and L3-labelled PPH-window positions. Labels must be in a continuous sequence to be part of the same chain. If just one of L2 or L3, or neither, boundary range is identified, finish the algorithm.
2. Identify valid pairs of L3→L2 boundary ranges, based on the assertion that L3 must be at a more dorsal location along the shank than L2; and this transition point between the L3-L2 candidate pair is immediate (i.e. L3 range is directly “on-top” of L2 range).
3. If there exists a single valid L3-L2 boundary pair, continue to (4). If there are multiple, select the one with the highest cell count and continue to (4). If there are no valid pairs (i.e. “L3” is below and/or disconnected from “L2”), select the boundary with the highest cell count, discard the other and continue with this L3- or L2-labeled boundary only.
4. For the L3 and L2 boundaries (if available). Each boundary (“start” and “end”) has a corresponding window, which extends ±180 μm relative to start and end. For L3 boundaries: define the start as the start-depth of the start-window-corresponding-start-edge; and the end as the end-window-corresponding-centre (i.e. L3→2 boundary crossing). For L2 boundaries: define the start as the start-window-corresponding-centre (i.e. L3→2 boundary crossing); and the end as the end-window-corresponding-end-edge.

These stringent boundary assertions are plotted as the colored lines in **Figure S3A-B**.

Using the waveform-amplitude-defined shank-depth-distance of each recorded mEC cell, if this distance fell within one of (up to) two layer boundaries, it was accordingly classified as L3 or L2 and otherwise, ignored for downstream analysis.

### mEC→Hpc L2/3 circuit model cell grouping assignments for Hpc cells

We designated cells recorded in Hpc-implanted animals as being “mEC L2o” (mEC layer 2 ‘ocean cells’) or “mEC L3/2i” (mEC layer 3 and layer 2 ‘island cells’)-targeted (**Figure 3B-C**). Firstly, if according to the electrophysiologically-guided shank anatomical overlay, the estimated layer of the cell was not deemed to be in Pyr., Rad/LM; DG or CA3, it was labelled as ‘none’ and not used for further cell-based analysis. Otherwise, the mEC layer-specified target grouping was made as follows: (1) identify the recording channel location according to maximum waveform amplitude (described above); (2) if this location was below or above the hippocampal fissure reference channel, label it as mEC-L2o-targeted or mEC-L3/2i-targeted, respectively. For cells located to shanks where the hippocampal fissure could not be reliably identified due to incomplete screening sessions, this hf channel reference was approximated based on the anatomical overlay (guided by complete hf and Pyr reference channel points from the other shanks).

### Spike-phase coherence (Rayleigh vector)

To assess spike-phase-coupling strengths to oscillatory signals (IMFs) extracted by mEMD, the mean vector length (Rayleigh vector) was calculated for the spike-sampled phases for a given cell.

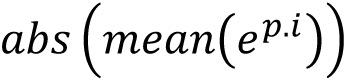

Where *p* is the vector of spike-sampled phases (in radians) and 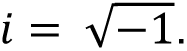 We also assessed the significance of spike–theta phase coupling using the Rayleigh test for non-uniformity, using the astropy.stats.rayleightest function in Python. For theta-coupling analyses presented in **Figure 3** and **S3**, cells with significant (p < 0.01) spike-theta coupling were used: this preserved the vast majority of cells, with no change to the results presented in either case. Also, as Rayleigh vector measurements are sensitive to overestimating phase coherence for lower sample numbers, in any instances where fewer than 200 spike-phases were present, these values were excluded.

### Inter-Spike-Interval histogram and burst index

Inter-spike-interval (ISI) histograms were computed for each cell as follows. The ISIs between ordered spike times of the cell at the original sampling rate (3 kHz) were computed (numpy.diff function in Python) and converted into milliseconds. This ISI vector was then converted into a histogram curve, using 1 ms bins spanning 0-1000-ms. The curve was normalised by its sum. The burst index was calculated from this histogram by calculating the proportion of ISIs < 10 ms, as described elsewhere [Harris et al., 2025]. The results did not change when this burst index calculation was done further ignoring ISIs < 1 ms. We did not apply this low-refractory filtering criterion for the analysis presented.

### Cell perturbation phenotype embedding with Factor Analysis

We defined the cell perturbation phenotype embedding by applying Factor Analysis, asserting 2 Factor components, to a [cell-grouping-type x firing-metrics] effect size feature matrix (sklearn.decomposition.FactorAnalysis Python module). Each effect size element of this matrix corresponded to the SD-normalised bootstrapped resampled S305N-minus-Control mean difference estimation value (i.e. the black dots in **Figure 3D**; Cohen’s d).^80^ The resulting factor loadings for each firing metric produced projection vectors to define the embedding, where factor coordinates of cell-grouping effect-size versus control vectors were given by the dot product between this vector and the two factor loadings. Error bars shown in the plots in **Figure S3F** were defined in the same way by taking the lower- and upper 95% confidence intervals (i.e. black lines in **Figure 3D**) as input vectors to project onto the same perturbation phenotype embedding space.

### Prediction of theta cycle frequency from cell spiking activity using Generalised Linear Models

To assess linear relationships of cell firing properties to cycle-specific theta frequency, Generalised Linear Models were constructed for 2D sessions for a given theta layer reference (mEC, DG or CA1) as follows. Theta cycles detected and filtered (as outlined previously) were used to define a cycle-wise prediction vector. For prediction accuracy validation (see later), these cycle-wise frequency values were also stored as percentile-binned values, using 5 percentile bins. For each of these cycles, cell-wise firing-rate vectors were computed, taking the firing-rate value for each cell as the number of spikes fired in the cycle, divided by the trough-to-trough duration of that cycle in seconds. The corresponding mean locomotion speed was also used as an additional explanatory feature. For each cell- or speed feature identity, these cycle-wise feature values were z-scored using a Standard Scaler (sklearn.preprocessing.StandardScaler Python module). The scaled neural and behavioural predictors were then concatenated to form the full feature matrix used for Generalised Linear Model (GLM) fitting. To assess the prediction validity of a given model, we iteratively performed 80% train-test-split operations on the data, fitting the scaled feature matrix to the response column (theta cycle frequencies). To measure the prediction accuracy, this model was used to predict the theta-cycle-frequencies – which were then converted into percentile bin memberships – of the test portion, taking the percentage of correct frequency bin assignments as the accuracy. Models were considered valid if the 1st percentile of 1000 test-train-split accuracy was above chance level (20%); i.e. if over 99% of the train-test-split iterations significantly predicted theta cycle frequency percentile bin above chance. We stored the full model by fitting the GLM as before to all cycle-wise observations. For between-animal comparison, model coefficient vectors were normalised by taking the absolute coefficient values, and dividing these by the standard deviation. Finally, for each model, we defined coefficient thresholds according to this normalisation procedure that separated the cells contributing to above-chance prediction accuracy (“sig.”) from those that did not (“insig.”). Here, we followed an iterative procedure as follows. Coefficient percentile thresholds from 0-to-100, in 2% intervals were iterated over to define specific cells whose feature information was to be shuffled. Sub-iterating over 20 test-train-splits, feature-shuffling was applied to cell firing rate vectors (random resampling of cycle-wise firing rate values without replacement) whose absolute-value coefficient values were above this percentile threshold. Models were trained on 80% of this shuffled feature matrix; and the prediction accuracy computed as before. Taking the sub-iteration-wise mean produced upward-trending average prediction accuracy curves for each coefficient percentile threshold [x-axis], which accordingly increased as the proportion of shuffled features [cells] decreased. The percentile value that corresponded to the highest percentile where prediction accuracies remained above chance was used to define the raw, normalised and percentile threshold used to distinguish “sig.” cells from “insig.” cells.

### Theta cycle frequency transition matrices and Inflexibility score

Theta cycle frequency transition (TCT) matrices (introduced in **Figure 4**) were derived as follows. For each separate recording session, quartile percentile bins were defined using the distribution of theta cycle frequencies of theta cycles detected as described above. This meant that each percentile bin had an equal number of designated theta cycles for each session. Importantly, this also meant that the percentile bins (quartiles) used for these frequency-based TCT matrices were defined independently for each (animal and) recording session, i.e. differences in the properties described by these matrices would not be biased by mean theta frequency differences as covered by prior analyses in Figure 2. TCT matrices were computed for individual, non-overlapping time windows of 11.5-seconds fixed length. This length was defined as the average of animal-median lap duration observed in 1D sessions. For a given window, the corresponding TCT matrix was calculated as follows.

1. Initialise the TCT matrix as 4 x 4 zero-matrix, *T*, where each element *i*, *j* respectively corresponds to the theta-cycle-frequency percentile bin in cycle [*n*] and [*n* + 1]
2. Identify all the theta cycles occurring within the window (adhering to exclusion criteria as outlined in earlier in theta cycle detection section)
3. Identify cycle pairs [*n*]; [*n* + 1] here: ensuring [*n* + 1] is in the same cycle chain as [*n*]
4. Iterate over these cycle pairs, adding a value of 1 to the TCT matrix *T_i_*_,*j*_ where indices *i* and *j* are the theta-cycle-frequency percentile bins of cycle [*n*] and [*n* + 1], respectively Each TCT matrix was then normalised such that the transition probabilities summed to 1:

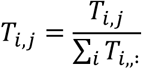

For cases of empty i-columns (i.e. no theta cycle [n] with percentile-bin i were observed): *T_i_*_,∶_ = [0, 0, 0, 0]

In addition to the exclusion criteria outlined earlier, a valid TCT matrix was further excluded from downstream analyses if fewer than eight total transitions were present in the window.

To calculate the inflexibility score of a given TCT matrix (**Figure S4A-B**), we defined two TCT masking matrices: *T^inflex^* and *T^flex^*; where diagonal [cycle-frequency transition repeats] or non-diagonal [cycle-frequency transition changes] were respectively set to a value of 1; and then normalised such that their total sums were equal to 1, giving relative weights as depicted in **Figure S4A**. “Inflexible” and “flexible” values (*I* and *F*) were then taken as the dot-product of the vectorised TCT matrix from each of these vectorised TCT masking matrices; and the inflexibility score then taken as:

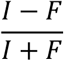

### Assessment of inflexible fast TCT spiking and gamma correlates

To assess spiking and gamma-oscillatory correlates of fast inflexible cycle transitions (**Figure 5**), for each session, following the percentile-binning and exclusion parameters as outlined above, we first identified fast-theta cycles (whose trough-to-trough frequencies fell into the fastest quartile bin). Cycles that did not precede an immediately successive cycle were discarded. For these remaining fast-cycles [*n*]; cycle-pairs were defined and grouped as “infex.” and “flex” according to whether the successive cycle [*n* + 1] respectively did not or did fall into the fastest quartile bin. For each cycle pair, we defined the zero-reference (“trigger”) as the [*n*]→[*n* + 1] trough boundary between the cycles. These sets (inflex. or flex.) cycle-transition-trough-trigger timepoints were each used to compute: (i) pre-z-scored theta-IMF signals and (ii) [cell x time] binary spike rasters (at the same sampling rate as the IMF, 3 kHz). For each recording session, this produced (i) a zero-time-centred triggered theta trace; and (ii) a zero-time-centred [cells x time-from-trigger] average raster response; which was then binned (bin size: 5 ms). The inflex. and flex. -triggered and -binned cell firing rasters were then z-scored using cell-wise mean and SD common to both matrices (i.e. normalisation parameters derived from the concatenated -1000 ms to +1000 ms responses from both transition-types) to permit comparison. The animal-averaged triggered theta signals were constructed using bootstrapped resampling to account for animal bias (see statistical details section above); and these averaged response curves used to define the “theta-cycle-[n] response windows” for spiking correlate analysis. Here, the zero-reference time stamp was taken as the end of theta-[n] (by definition); and then the next closest trough preceding this zero-timepoint as the start of cycle-[n]. This theta-[n] window was then extended by approximately π/2 radians on each side (taking the trough-to-trough period, multiplying by 0.25, and subtracting and adding this to the start and end timepoints, respectively). This extension procedure was implemented to negate potential under-estimation of (mainly) L2-related firing response scores, as these tended to occur close to theta troughs (the theoretical edges of cycle-[n]). The theta-[n] firing response scores of each cell were taken as the maximum (binned, z-scored) firing rate values within the inflex. and flex. theta-cycle-[n] response windows; and the inflexibility-related spike modulation score taken as the inflex.-flex. difference. These cell-wise inflexibility-related spike modulation score differences were used for the difference estimation analysis shown in **Figure 5E**. A mirroring analysis was used to investigate the inflexibility-related theta-gamma modulation presented in **Figure 5F**. Here, during the triggered averaging stage, supra-theta spectrograms (pre-z-scored, for each frequency) were computed as described earlier, and the flex. and inflex. -triggered responses were computed as before, producing two (flex.- and inflex.-) [frequency x time-sample] zero-centred averaged spectral responses. Using the aforementioned triggered theta signal corresponding to each spectral response, these spectral responses were phase-binned into two modulograms (0°-360° [*n*] and 360° – 720° [*n* + 1]); that were concatenated for visualisation purposes (**Figure 5F**, top). For each theta-cycle-transition type, and each frequency band, the modulation score was taken (described in previous section), producing for each session-trigger-type intersection, a supra-theta-frequency-wise modulation score curve. The inflex.-minus-flex. difference between these curves was calculated for each session; and then plotted using bootstrapped resampling (**Figure 5F**, bottom).

### Identification of CA1 place cells in the virtual 1D virtual environment

To identify spatially-tuned principal CA1 cells (place cells),^133^ the mouse’s positions on the 4-meter 1D VR running track were binned into 5 cm bins. For each recording day, the occupancy map was calculated as the amount of time (in seconds) the animal spent in each position bin. For each cell, the spike-count map was calculated as the total number of spikes fired in each position bin. Cells that fired fewer than 200 spikes were disregarded. The rate map for each cell was then calculated by dividing the spike-count map by the occupancy map; and then smoothed using a gaussian kernel (SD = 1.5; scipy.ndimage.filters.gaussian_filter1d Python module). Additionally, for each cell, 1000 “null” rate maps were calculated, each time by defining a null spike-count map via randomly sampling from the inter-spike-interval times, without replacement; and taking the null rate map by dividing by the occupancy map and smoothing as above. For each cell, the upper confidence interval was defined as the maximum 99.5th percentile of each position bin. A cell was considered a place cell if any of the position-wise firing rate values fell above this threshold.

### Immunohistochemistry and image analysis

#### Brain Preparation

Mice were transcardially perfused with phosphate-buffered saline (PBS), followed by 4% paraformaldehyde (PFA). Brains were post-fixed in 4% PFA for a maximum of 24 h and subsequently washed three to four times in PBS. Brains were cryoprotected in 30% sucrose in PBS for approximately 3 days, until they sank to the bottom of the solution.

#### Brain Sectioning

Brains were embedded in optimal cutting temperature (OCT) compound in labelled moulds, with orientation recorded for each specimen, and rapidly frozen using isopentane (2-methylbutane) cooled on dry ice. Embedded brains were stored at −80°C until sectioning. Brains were sectioned at 30 µm thickness using a freezing-stage microtome. Sections were collected sequentially into individual wells of a 48-well plate containing cryoprotectant composed of glycerol, ethylene glycol, distilled water, and 10× PBS in a 3:3:3:1 ratio (500 µL per well). Sections were maintained in their original order of collection and stored at −20°C in cryoprotectant until further processing.

#### Immunohistochemistry

Free-floating tissue sections were washed in phosphate-buffered saline (PBS) to remove excess cryoprotectant before antigen retrieval in citrate buffer (0.735 g sodium citrate in 50 mL distilled water, pH 7.0) at 80°C for 30 min. Sections were subsequently photobleached individually in PBS using a MERSCOPE photobleaching lamp for 11.5 h at 4°C. Following photobleaching, sections were blocked in 10% donkey serum and 0.3% Triton X-100 in PBS for 3 h at room temperature. Sections were then incubated for 48 h at 4°C with primary antibodies diluted in PBS containing 1% donkey serum and 0.1% Triton X-100: mouse anti-TBR1 (1:250; Proteintech, 66564-1), goat anti-Reelin (1:250; R&D Systems, AF3820), chicken anti-calbindin (1:250; Invitrogen, PA5-143561), and rabbit anti-phosphorylated tau (pT231; 1:500; Abcam, ab151559).

Following three washes in PBS, sections were incubated for 2 h at room temperature with the following secondary antibodies diluted in PBS containing 1% donkey serum and 0.1% Triton X-100: donkey anti-mouse Alexa Fluor 647 (1:500; Invitrogen, A-31571), donkey anti-goat Alexa Fluor 568 (1:500; Invitrogen, A-11057), donkey anti-chicken Alexa Fluor 488 (1:500; A78948), and donkey anti-rabbit Alexa Fluor 750 (1:500; Abcam, ab175731). Sections were washed three times in PBS, counterstained with DAPI (1:1000) for 15 min, and washed a further three times in PBS. Finally, sections were mounted using ProLong Diamond Antifade Mountant and coverslipped. Three to four sagittal tissue sections, arranged in anatomical order, were mounted on each slide.

#### Imaging

Fluorescence images were acquired using a custom-built spinning-disk confocal imaging system based on a Nikon Eclipse Ti2-E microscope equipped with a NIR-optimized laser illumination panel (89 North) and a CrestOptics X-Light V2 spinning-disk confocal unit fitted with a 50–250 µm spiral disk. Fluorescence signals were captured using four ORCA-Fusion cameras (Hamamatsu), each equipped with an emission filter covering one of the following wavelength ranges: 400–480 nm, 495–560 nm, 565–647 nm, and ≥655 nm.

The medial entorhinal cortex was imaged in each section using a 60× oil-immersion objective. Tiled image acquisition was used to capture the region of interest, with the tile grid adjusted according to the size of the entorhinal cortex in each section. Adjacent tiles were acquired with 10% overlap.

For each region of interest (entorhinal cortex), the initial focal plane was identified using the microscope’s coarse and fine focus controls. Z-stacks were acquired by collecting additional optical sections above and below the initial focal plane to capture the tissue across multiple depths. Laser intensities were established at the beginning of imaging and maintained consistently across all samples.

Image tiles were saved separately and organised into folders corresponding to individual tissue sections within folders labelled by animal identification. Automatic tile stitching was not performed during image acquisition.

TBR1, Reelin, calbindin, and phosphorylated tau at threonine 231 (pT231) were imaged using the 647, 568, 488, and 750 nm channels, respectively. DAPI was excited using a 405 nm laser.

#### Cell segmentation

Nuclei were segmented from stitched z-mean DAPI images with a classical watershed pipeline (Python, scikit-image). Images were background-corrected by subtracting a Gaussian estimate (sigma = 30 px) and smoothed (sigma = 2 px). A global Li threshold, the median across sampled windows, defined the foreground; objects under 100 px were discarded. Seeds were local maxima (minimum separation 6 px) of a 0.6:0.4 blend of smoothed intensity and the Euclidean distance transform, and watershed ran on that surface within the mask. Labels of 100-4000 px were kept, relabelled consecutively, and dilated by 5 px. Processing used overlapping tiles, retaining labels centred in each tile core. mEC, mEC-layer-2 and mEC-layer-3 polygons were drawn onto each section using TBR1 marker immunoflourscence to define layer masks used for downstream processing and analysis.

#### Reelin and Calbindin molecular labelling

To label mEC cells as positive or negative for Reelin or Calbindin, the following was first applied identically (unless specified) to each marker for every stained section. The immunolabelled image was loaded and only pixels within the pre-defined mEC mask were considered. Lower-bound thresholds were iteratively defined, using percentile values ranging between 90 to 99 (interval of 1.00). For Calbindin staining only, an additional upper-bound threshold was used, defined as 0.5 x the maximum pixel flourescence value (it was never the case that this upper-bound threshold was lower than the lower-bound threshold). This upper bound was used to discourage the selection of interneurons in the mEC, which are reported to show extremely high calbindin levels.^134–136^ Using these thresholds, all pixels that fell within these limits were recorded as positive. For each cell, if its mask contained at least 300 positive pixels, it was considered positive-labelled for that marker. Once this programme had been run, visualisation plots were made using the napari Python plugin [REF https://doi.org/10.5281/zenodo.3555620]. Here, for each lower-bound percentile threshold (using the same for Reelin and Calbindin), cells were colored if they were positive for either Reelin and/or Calbindin. Each of these section images were inspected by multiple experimentors to determine a suitable threshold. The criterion used were: (i) a well-defined layer 2 with Reelin+ cells; (ii) L2 Calbindin+ island cells all showing positive labelling with minimal spillage onto isolated Calbindin+ L2 cells. The determined lower bound percentile threshold,used for the analysis presented in **Figure 6** and **S5** was 93.00.

#### Normalisation of t231 intensities

To normalise pTau intensity measurements between sections, each cell-wise mean t231 immunoflourescence value was divided by an estimate of background flourescence. This valuem was defined as the fith percentile of all non-zero pixels in the t231 channel image. We noted that the results presented in Figure 6 all held when different or no normalisation parameters were used.

---

**Figure S1:**
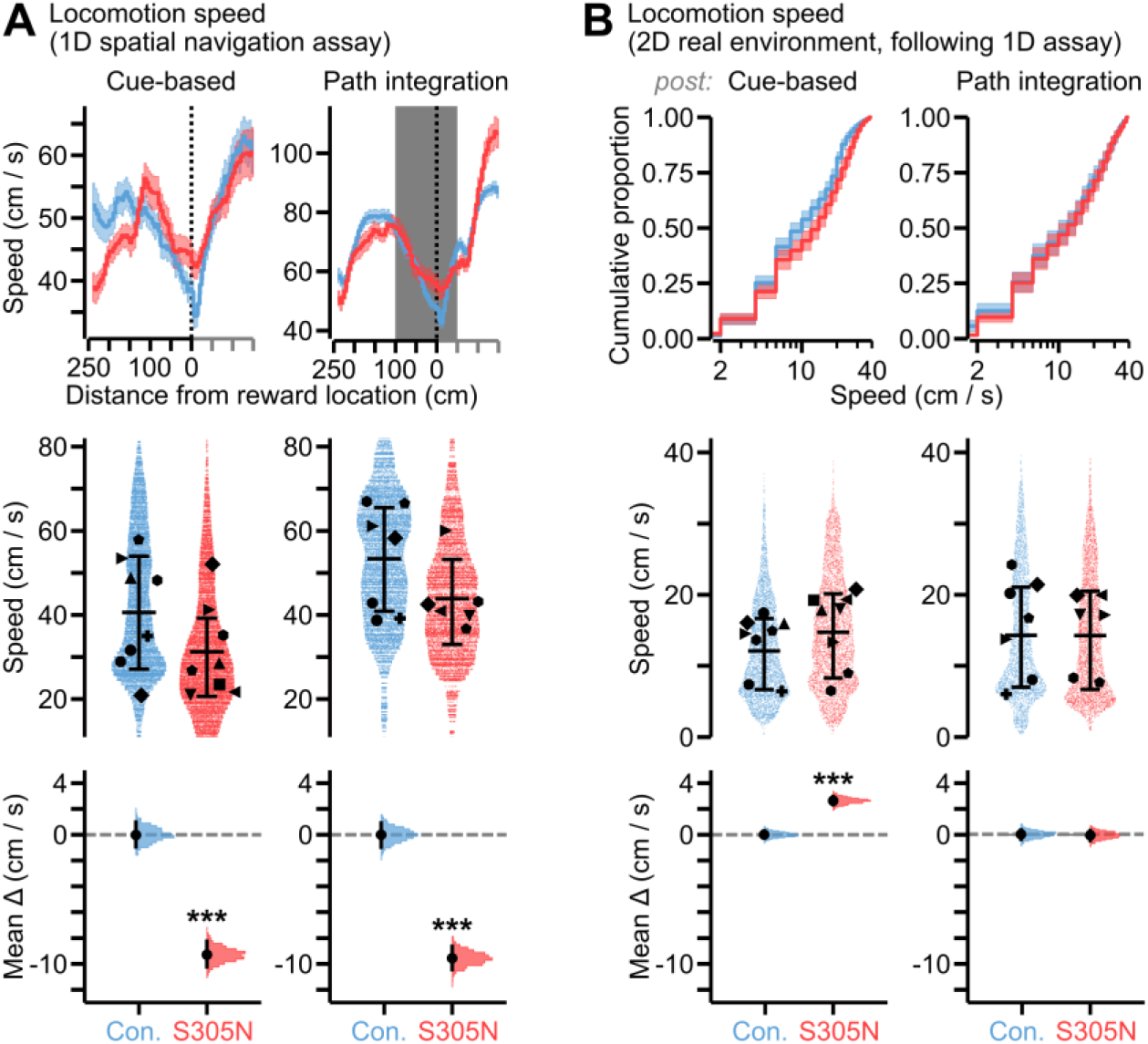
Locomotion speed difference analysis, related to Figure 1 **(A)** Speed differences in the 1D spatial navigation assay for “cue-based” (left) and “Path integration” (right) session types. Top: mean speed profiles (y-axis) as a function of track position. Dark fill on right plot: indicates cue-les section of track. Coloured line and fill: bootstrapped mean ± SEM. Middle: beeswarm plot showing lap-wise mean speed of track traversals. Coloured points: mean lap speeds; black lines: mean and interquartile range; black markers: animal means (MMLP). Bottom: mean difference estimation of lap speeds between genotypes. **(B)** Speed differences in the subsequent 2D environment sessions that followed “cue-based” (left) and “Path integration” (right) 1D session types. Top: cumulative distribution histograms of instantaneous speeds. Coloured line and fill: bootstrapped mean ± SEM. Middle: beeswarm plot of 11.5-sec (animal-wise median lap traversal time in 1D environment)-windowed mean instantaneous speeds. Coloured points: mean windowed speeds; black lines: mean and interquartile range; black markers: animal means (MMLP). Bottom: mean difference estimation of windowed speeds between genotypes. *n* = 8,7 control and 8,6 S305N KI animals for “cue-based” and “Path integration” sessions, respectively. *** p < 0.001; bootstrapped resampled permutation test.

**Figure S2:**
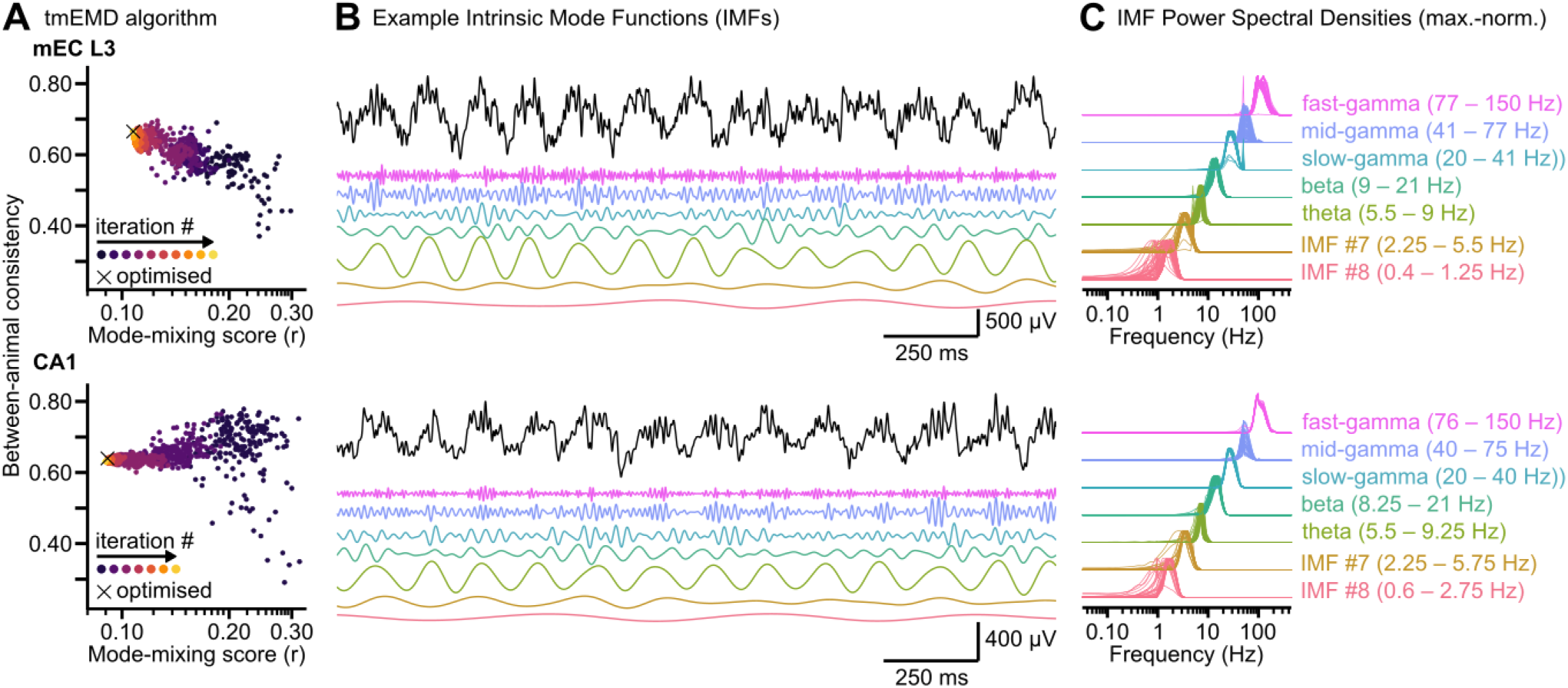
Oscillatory decomposition of LFP signals using Tailored Masked Empirical Mode Decomposition, related to Figure 2. **(A)** The tmEMD algorithm^69^ was separately applied to LFP signals recorded from either mEC- (top) or Hpc-implanted animals. Scatter plot shows the animal-averaged mode-mixing scores (x-axis) against the animal-averaged between-subject consistency scores (y-axis). Colored dots: tmEMD iteration batch number; “X”-marker: corresponds to the optimised set of masking frequencies to be used for oscillatory decomposition using masked Empirical Mode Decomposition (mEMD) [Deering & Kaiser, 2005] (for details, see **STAR Methods**). **(B)** Example LFP trace (excluding fastest IMF [#1] (black line) and intrinsic mode functions (IMFs, referred to as oscillatory signals) extracted using mEMD informed by the tmEMD-based mask frequency solution **(A)** for an example mEC- and Hpc-implanted animal (rows). **(C)** Power spectral density (PSD) curves for all IMFs extracted (colored lines), normalised to the maximum power. Right-most text: frequency band names for each IMF (referred to in text); with approximate frequency ranges in brackets, corresponding to 90% AUC of animal-wise mean IMF PSD curves.

**Figure S3:**
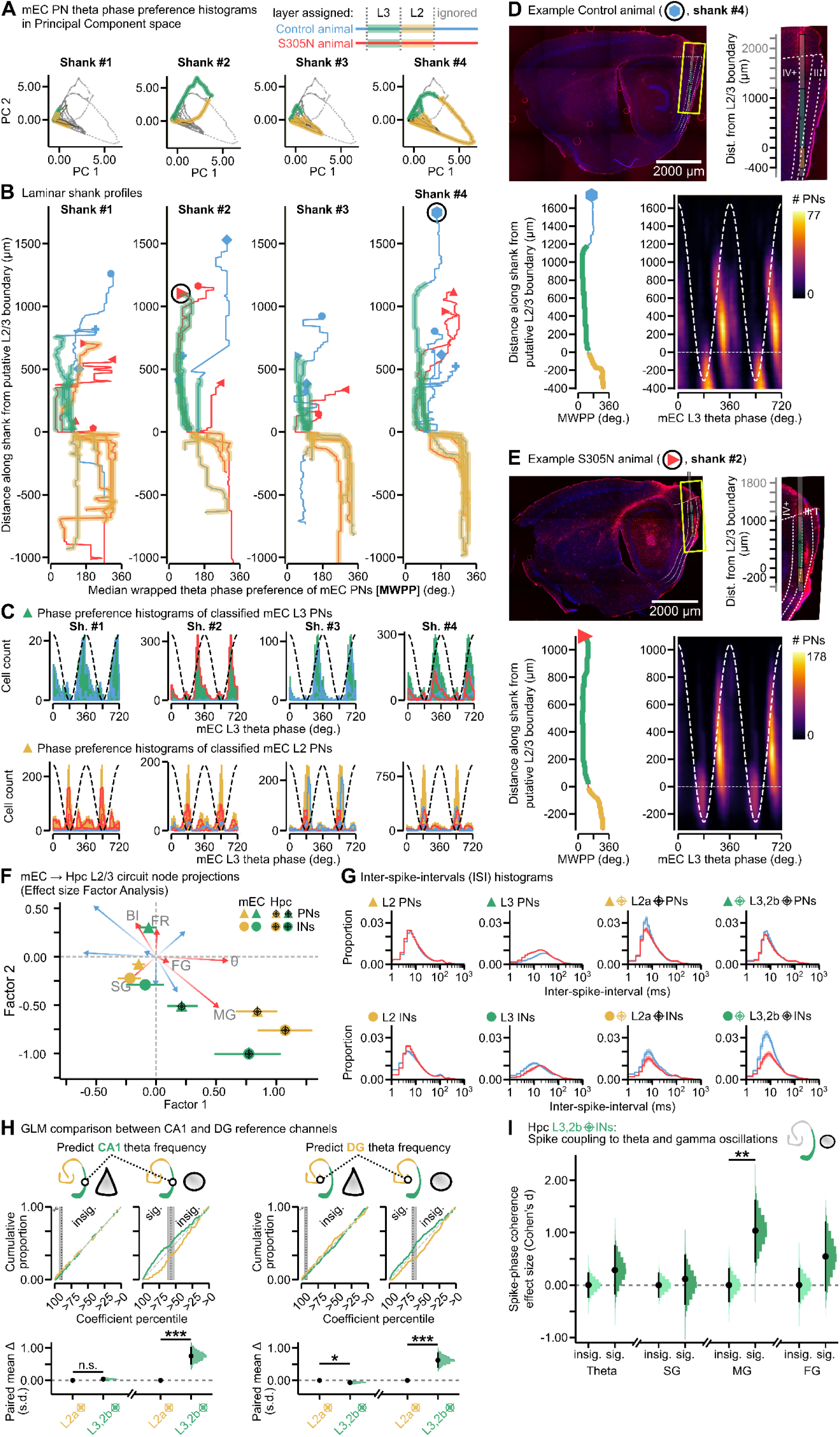
Layer 2 and 3 boundary assignment in mEC shanks and additional spiking analysis, related to Figure 3. **(A-B)** mEC L3-referenced-theta-phase-preference histograms (PPHs) of mEC PN cells were constructed from sliding windows along Neuropixels 2.0 shank probes to guide L2/3 boundary definitions for each shank. For each shank (columns) with a valid layer mapping, the sliding-windowed PPH is plotted in PCA space **(A)**. Black lines: trajectories of all (valid) shanks corresponding to the column title. Grey dots: PCA projections of PPH profiles from other shanks. The median phase preferences from each PPH (wrapped around 240° from theta peaks [0°]) instructed the assignment of L2 or L3 labels, which following a stringent set of inclusion criteria, would define L2 and L3 boundary regions on each shank probe (thick coloured lines; see **STAR Methods**). This median-PPH-based assignment is plotted as a function of distance from the putative L2/3 boundary distance in **(B)**. Markers and thin line colors: animal and genotype identity. **(C)** PPHs of mEC PNs assigned to Layer 3 or 2 (rows) for each shank number (columns). Colored fill/colored lines: PPH using all cells / from individual animals, colored according to genotype identity. **(D-E)** Example shank reconstruction overlay onto anatomical sections from a Control **(D)** and S305N KI **(E)** mice; corresponding shanks highlighted by the black circles in **(B)**. Top row: histological section with GFAP (red) and DAPI (blue) staining. White dashed lines: layer boundaries (guided by Allen Mouse Brain Atlas^86,87^). Rectangle box: shank overlay (height to scale, width not to scale) with assigned L3 and L2 boundaries as faded colour fill. Yellow rectangle: zoomed-in section shown on the left image. Bottom row, left: median PPH trajectory relative to L2/3 boundary as in **(B)**. Bottom row, right: sliding-window PPHs (using non-wrapped phase preferences) as a function of L2/3 boundary distance (y-axis). **(F)** Effect size factor analysis projections of cell groupings related to Figure 3D. Error bars: 95% CI projections, see **STAR Methods**. **(G)** Inter-spike-interval histograms of cells from each genotype for PNs (top row) and INs (bottom-row) of mEC and Hpc cells grouped according to the simplified mEC→Hpc L2/3 circuit model (subplot titles). Colored lines and fill: resampled bootstrapped mean ± SEM for each genotype. **(H)** GLM coefficient comparison analysis as in Figure 3I-J comparing Hpc cells predicting either CA1- or DG-referenced theta cycle frequencies (columns). **(I)** Comparison of sig. versus insig. Hpc L3/2i-targetted INs spike-phase-coherence to theta, slow-gamma, mid-gamma and fast-gamma oscillations (x-axis), using bootstrapped resampled effect size (Cohen’s d) to normalise the sig.-cell associated differences between the oscillatory signals. Sample sizes are given as (Control, S305N). Number of cells: mEC L2 PNs (7081, 9473), L3 PNs (3886, 4220), L2 INs (1323, 1287), L3 INs (679, 275); Hpc L2o-targeted PNs (179, 325), L3/2i-targeted PNs (333, 432), L2o-targeted INs (79, 123), L3/2i-targeted INs (78, 162). Number of animals: mEC (6, 6), Hpc (3, 3). Recording sessions: mEC (64, 72), Hpc (28, 25). *, *** in **(H)**: p < 0.05, 0.001: paired bootstrapped permutation test, with Bonferroni correction. ** in **(I)**: p < 0.01: bootstrapped resampled permutation test, with Bonferroni correction.

**Figure S4:**
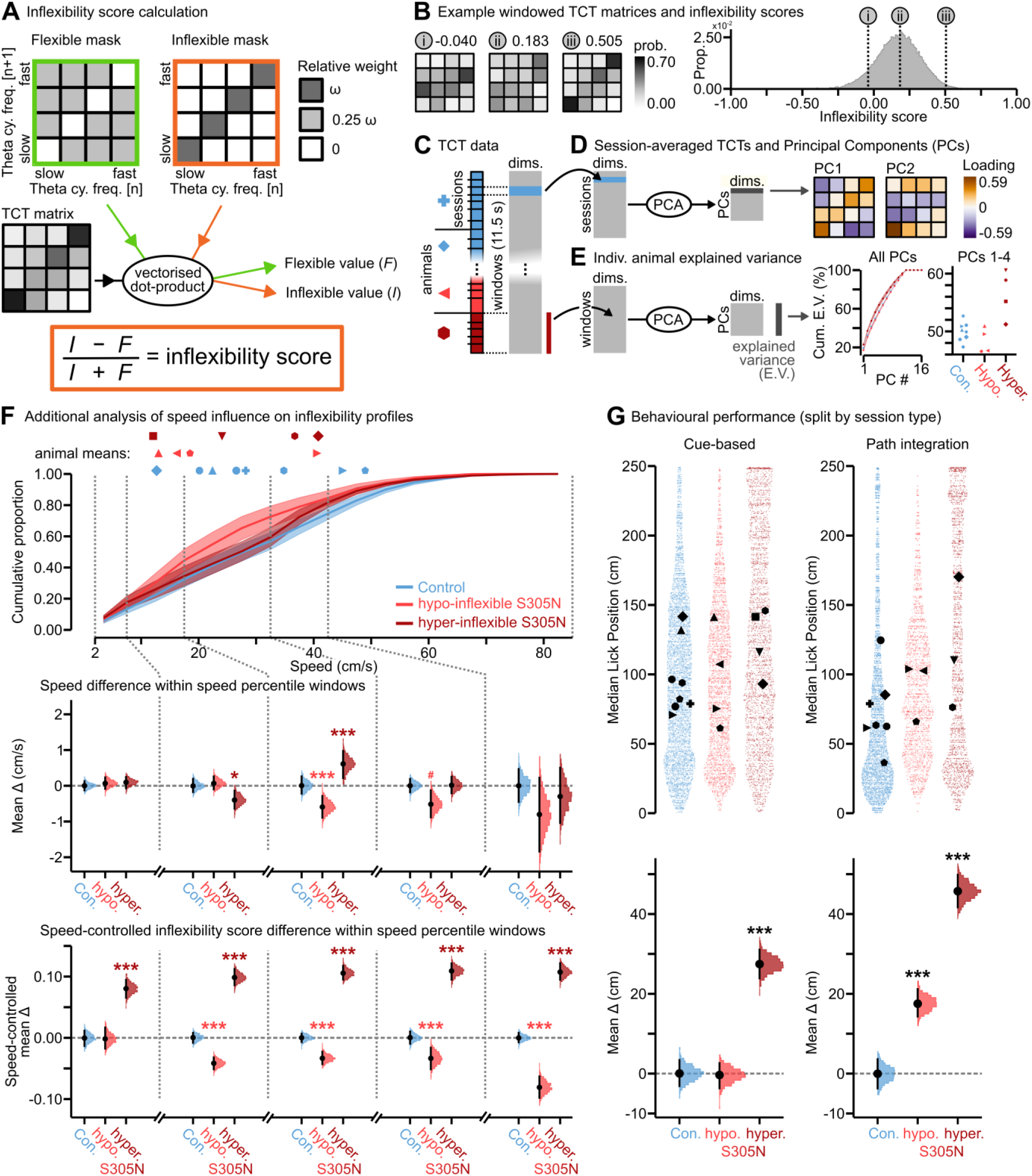
TCT inflexibility score calculation and dimensionality analyses, related to Figure 4. **(A)** Inflexibility score calculation (see **STAR Methods**). **(B)** Example windowed TCT matrices (left) and their corresponding inflexibility scores (dotted lines) plotted on the histogram (right) of all windowed inflexibility scores calculated across all animals. **(C)** Schematic showing the data structure of TCT feature matrices for PCA-based calculations. **(D)** Averaging windowed TCT feature vectors for each day-wise recording session defined the session-wise TCT feature matrix (left), where Principal Component Analysis (PCA) was applied. The first two principal components (converted into 2D TCT matrix formats) are shown on the right, and these were used to project each session-wise TCT feature vector onto the PC space shown in Figure 4F. **(E)** PCA was run separately on bootstrapped resampled TCT feature matrices from each animal. The average explained variance (E.V.) of the resulting Principal Components (PCs) was used to compare the relative dimensionality of TCT statistics between genotype subgroups. The two plots on the far-right show: (left) cumulative variance explained (y-axis) as a function of number of PCs (x-axis). Coloured dots and fill: mean ± SEM for each subgroup; and (right) beeswarm plot of animal means of total variance explained by the first four PCs (y-axis). **(F)** Paralleled locomotion speed and inflexibility score analyses. Top: cumulative histograms of speed distributions (using same data as Figure 4G), which defined five equally-populated speed percentile windows (vertical gray dotted lines). Line and fill: bootstrapped M±SEM. Markers: animal means. Middle: bootstrapped resampled mean difference estimation comparing genotype subgroup speed differences within the corresponding speed percentile window. Bottom: speed-controlled difference in inflexibility scores for the same speed percentile windows. **(G)** Differences in behavioural performance between animals measured by median lick position (MLP), split by session type (columns). Top: beeswarm plot of bootstrapped lap-wise data points (coloured points) with resampled bootstrapped animal means as larger black dots. Bottom: bootstrapped resampled mean difference estimation. *, *** in (**F**-middle, **G**): p < 0.05, 0.001, bootstrapped permutation test, with Bonferoni correction; #: p < 0.05 before correction. *** in (**F**-bottom): p < 0.001, speed-controlled bootstrapped resampled permutation test, with Bonferoni correction.

**Figure S5:**
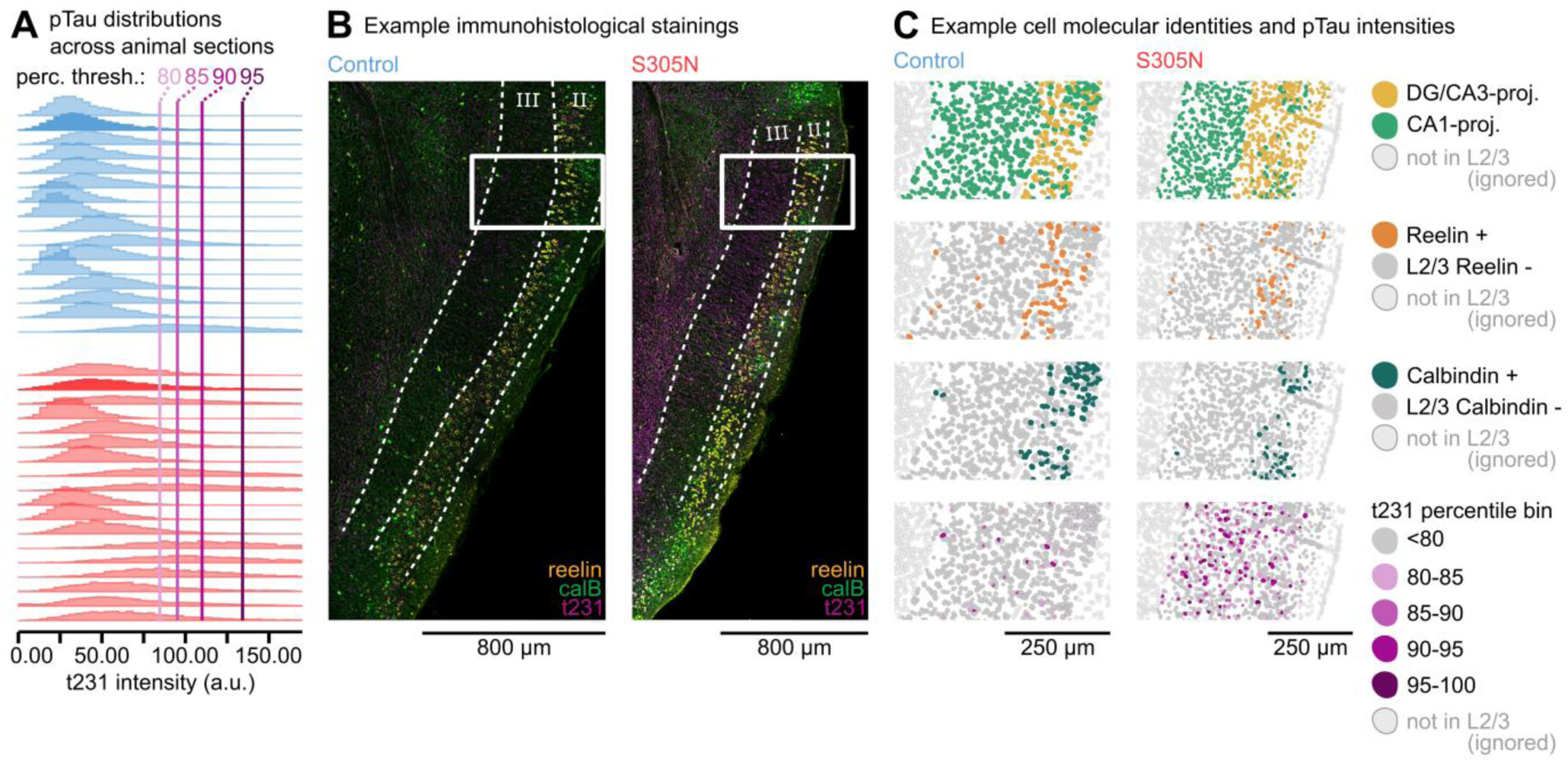
Immunohistology analysis details, related to **Figure 6** **(A)** Normalised t231 distributions of mEC layer 2 and 3 cells for each animal/section (stacked histograms). Bolder-colored histograms indicate the example sections presented in later panels. Colored purple lines: percentile thresholds used in (**C**, bottom). **(B)** Example sagittal, immunolabelled sections of example control (right) and S305N KI (left) animal sections. Identifiers are in the bottom-right of each image (DAPI, Calbindin [calB], Reelin, phospho-tau-231 [t231], respectively. Square inset: zoomed portion visualised in (**C**). **(C)** Visualisation of cell molecular phenotypes according to anatomical and immunoflourescence labels for the example Control (left) and S305N KI (right) animal sections. Top row: cell projection target groupings according to Figure 6B. Second and third rows: Reelin- and Calbindin-positive cells, respectively (see **STAR Methods**). Bottom row: cells with pTau intensities in the top 20% of the entire distribution from all animals are coloured in purple (deeper color for higher percentile bin within this top 20% range).

